# Linoleic acid remodels apolipoprotein E towards a compact, non-aggregating state

**DOI:** 10.64898/2026.12.07.771826

**Authors:** Sérgio M. Marques, Jan Cesnek, Aliaksandra Kursit, Saltuk Mustafa Eyrilmez, Anthony Legrand, Khushboo Rani, Joan Planas-Iglesias, Madhumalar Subramanian, Jiri Damborsky, Stanislav Mazurenko, Martin Marek, Zbynek Prokop, David Bednar

## Abstract

**Background:** Apolipoprotein E (apoE) is the primary lipid transporter in the brain, with the apoE4 isoform representing the strongest genetic risk factor for Alzheimer’s disease (AD). Although apoE sequesters polyunsaturated fatty acids like linoleic acid (LA) to counter lipid peroxidation, its initial interactions with unlipidated apoE remain poorly defined.

**Methods:** Combining virtual screening, multi-microsecond all-atom molecular dynamics (MD) simulations, and biophysical validation by nuclear magnetic resonance, tryptophan fluorescence, infrared spectroscopy, static and dynamic light scattering with numerical kinetic modeling, and electron microscopy, we characterized LA binding to the dimeric N-terminal domain (apoE-NTD_2_) and full-length (apoE-FL) apoE3 and apoE4 isoforms.

**Results:** MD simulations revealed that LA clusters anchor to positive surface residues before spontaneously intercalating into the N-terminal four-helix bundle, inducing conformational compaction of monomeric apoE-FL. NMR spectroscopy confirmed perturbations at W34/D35, the heparin-binding site, and the buried core, while infrared spectroscopy showed that global helicity is preserved. Tryptophan fluorescence indicated weak, non-specific macroscopic binding (*K*_D,app_ approximately 2.0–2.7 mM), and dynamic light scattering verified a marked decrease in hydrodynamic radius, reflecting the dissolution of pre-existing higher-order oligomers. Static light scattering kinetic modeling and electron microscopy demonstrated that LA inhibits apoE4 primary nucleation and aggregate elongation at apoE-FL:LA stoichiometries above 1:0.5, completely arresting its high intrinsic aggregation propensity at a 1:100 ratio.

**Conclusions:** Unlipidated apoE functions as a high-capacity fatty-acid scavenger, in which LA intercalation disrupts apoE4 self-association, providing mechanistic insights into nascent apoE lipidation and structural strategies to mitigate apoE4 toxicity in AD.

## Background

Alzheimer’s disease (AD) is a neurodegenerative disease and one of the main leading causes of death among elderly people. About 416 million people worldwide are estimated to lie somewhere on the AD continuum, of whom approximately 32 million have AD dementia and 69 million have prodromal AD, and it represents an enormous societal burden [1]. AD is a complex multifactorial disease, which is the reason why, to date, there are only a few causal treatments with limited indications and endangering side effects [2–4]. A hallmark of AD is the deposits of extracellular amyloid-beta (Aβ) senile plaques and intraneuronal hyperphosphorylated tau protein neurofibrillary tangles [5,6].

Apolipoprotein E (apoE) is a key regulator of lipid homeostasis and the principal cholesterol carrier in the brain. The three main isoforms (apoE2, apoE3, and apoE4) differ by one or two residues at positions 112 and 158. While apoE3 is the most common isoform, apoE4 is the strongest risk factor for late-onset AD, and apoE2 is neuroprotective [2,7]. Beyond its established role in Aβ clearance [8,9], non-lipidated apoE can aggregate *in vivo* and contribute directly to AD pathology [10,11]. The isoform is crucial for determining apoE function and its interplay with other important proteins and small molecules. Compared with apoE3, apoE4 impairs Aβ clearance, enhances tau pathology, dysregulates lipid homeostasis and metabolism, increases oxidative stress, and triggers inflammatory responses [9,12–14]. For all these reasons, apoE4 is a well-validated therapeutic target for AD [15].

To date, no crystallographic structure of full-length apoE (apoE-FL; Fig. 1A) has been determined due to its instability in aqueous solution and the high flexibility of its hinge and C-terminal domain (CTD). Instead, an NMR ensemble of a mutated apoE3-FL monomer has been solved (PDB ID: 2L7B; Fig. 1B), thereby elucidating its full-length tertiary structure and interdomain interactions, as well as its structural mechanism [16]. Conversely, multiple available crystallographic structures of the more stable apoE N-terminal domain (apoE-NTD; e.g., apoE3-NTD with PDB ID: 1BZ4 and apoE4-NTD with PDB ID: 8AX8) have revealed the structure and packing of its antiparallel four-helix bundle (Fig. 1C–1D). Using experimental and computational methods, we have previously investigated and compared the properties of full-length monomeric apoE (apoE-FL) and dimeric apoE-NTD (apoE-NTD_2_) [17,18]. We found that apoE4 exhibits a higher propensity for aggregation than apoE3. The NTDs of the two isoforms form crystallographic structures with distinct features, namely T- or V-shaped dimers with different tilt angles that may carry biological significance. Conversely, the CTD in solution remains highly flexible and inherently disordered. Furthermore, we studied the effects of Aβ-modulating drug candidates [19] on apoE4, demonstrating that 3-amino-1-propanesulfonic acid (tramiprosate), 3-sulfopropanoic acid (SPA), and 2-aminoethanesulfonic acid (taurine) decrease the aggregation propensity of apoE4 and revert its structure toward an apoE3-like conformational behavior [17,18].

**Figure 1.**
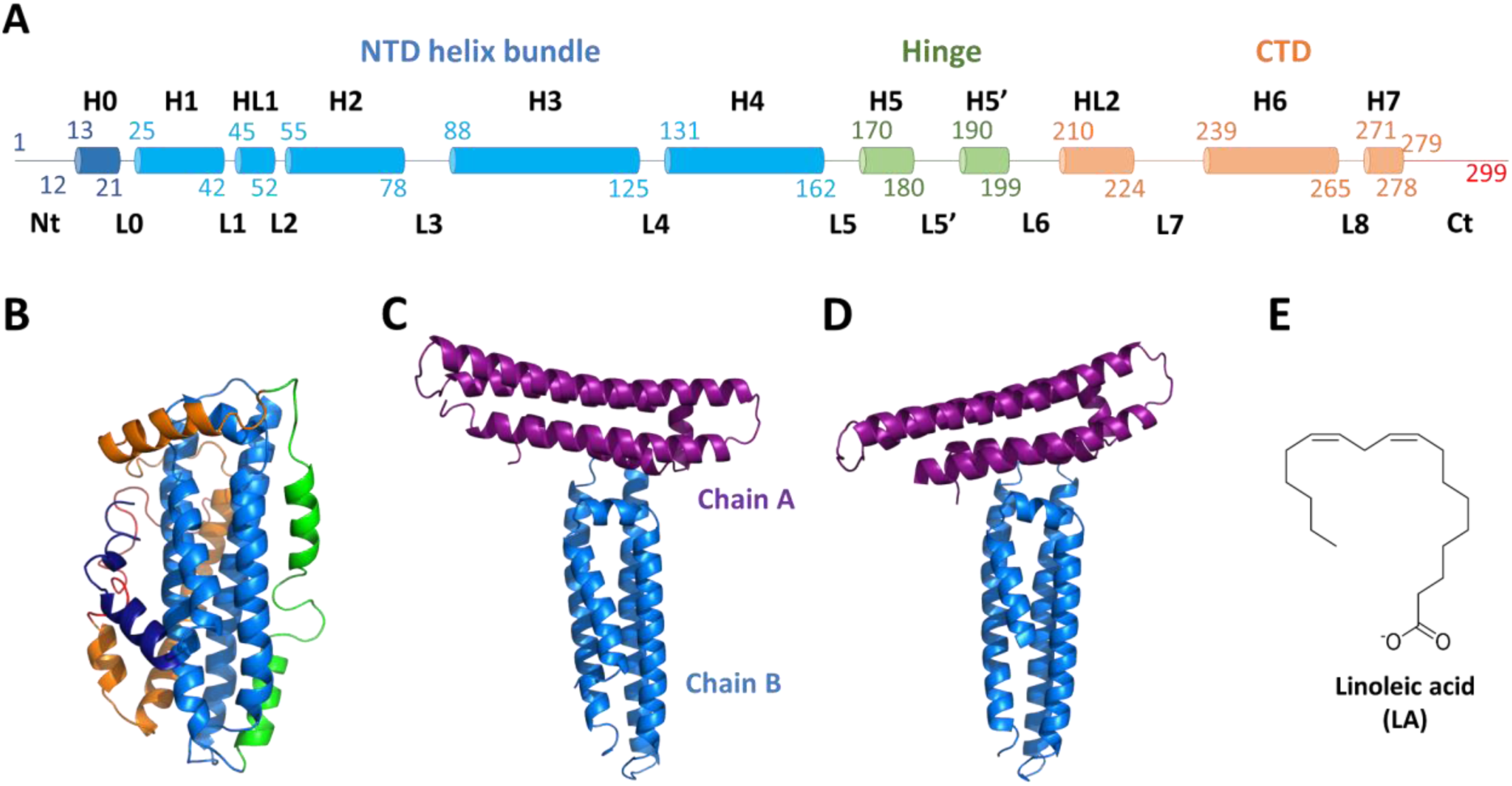
Structures of monomeric apoE-FL, dimeric apoE-NTD_2_, and linoleic acid (LA). **A) Sequence with the respective regions and secondary structure assignments:** flexible N-terminus (Nt, dark blue), NTD four-helix bundle (marine blue), hinge (green), CTD (orange), and C-terminus (Ct, red). **B) NMR structure** of apoE3-FL (PDB ID: 2L7B). The structure is colored according to the regions shown in A. **C) Crystallographic structure of T-shaped apoE3-NTD_2_** (PDB ID: 1BZ4). **D) Crystallographic V-shaped apoE4-NTD_2_** (PDB ID: 8AX8). Dimers in C and D are colored by their chains: chain A in purple and chain B in marine blue. **E) 2D structure of LA.**

Several apolipoproteins are known to form flat, discoidal phospholipid bilayer particles, commonly referred to as nanodiscs. Structural studies of apolipoprotein A-I (apoA-I) nanodiscs via NMR (PDB ID: 2N5E) and X-ray crystallography (PDB ID: 1AV1) have revealed an antiparallel, double-belt protein assembly encircling the outer perimeter of the lipid bilayer [20,21]. Similarly, apoE forms discoidal lipoproteins that are later converted to spherical particles [22–25]. The biogenesis of these lipidated structures requires a profound conformational reorganization of lipid-free apoE-FL from a “closed” to an “open” conformation [26,27]. However, the precise atomic-level mechanism driving these structural changes remains elusive, although preliminary studies have begun to shed some light on the process [22,28].

Linoleic acid (LA) is an 18-carbon essential omega-6 polyunsaturated fatty acid (PUFA; Fig. 1E) that must be acquired from nutrition and is the most consumed PUFA in our diet. It can be used as an energy source, converted to a polar phospholipid, and become an integral part of the membrane or even converted to compounds involved in cell signaling [29]. As a highly vulnerable omega-6 PUFA, LA possesses bis-allylic carbons that are exceptionally prone to non-enzymatic, iron-catalyzed lipid peroxidation when left free or unesterified in the aqueous neural environment [30,31]. Functioning as a metabolic gatekeeper, a structurally intact, well-folded apoE acts as a potent anti-ferroptotic factor by safely scaffolding and sequestering LA into stable lipid particles, thereby exerting a crucial indirect antioxidant property that limits the pool of substrate available for radical attack [32–34]. Analyzing how different apoE-FL isoforms interact with LA and undergo conformational reorganization may provide insights into the molecular mechanisms that control lipid-driven oxidative stress, helping clarify how the structural breakdown of the apoE4 interface leaves the brain vulnerable to the devastating lipid peroxidation cascade that triggers ferroptosis. Moreover, understanding how essential fatty acids, such as linoleic acid, structurally modulate apoE4 lipid-binding domains is critical for therapeutically targeting the cellular lipid and metabolic imbalances observed in AD and other neurodegenerative diseases [14].

Here, we describe how LA emerged from a virtual screening campaign as a potential binder of apoE4. We subsequently characterized the interactions of LA with apoE, both computationally and experimentally. We performed molecular dynamics (MD) simulations and their analysis, and validated the observations by multiple experimental methods. We comparatively studied apoE3 and apoE4 in their dimeric apoE-NTD_2_ and monomeric apoE-FL forms. Particularly, we focused on assessing (1) the binding sites and modes and the main interactions formed by LA with the proteins, (2) conformational changes induced by this fatty acid on apoE, (3) differences between apoE3 and apoE4 regarding their interactions, conformational stability, and other specific structural features, (4) the effect of LA on the aggregation kinetics of apoE-FL, and (5) what the structural changes imply for the earlier stages of apoE-FL lipidation.

## Methods

### Computational methods

#### Virtual screening

LA was screened with a hierarchical docking protocol, MM filtering, and semi-empirical quantum mechanics (SQM) rescoring. The steps are described below.

##### Ligand and protein preparation

LA was part of a library of compounds annotated in the mouse brain metabolome atlas [35]. Three-dimensional geometries were generated with the LigPrep module [36] of the Schrödinger suite using the OPLS3e force field [37], and protonation states were calculated with Epik [38]. The crystal structure of the apoE4-NTD complexed with the stabilizer compound 3 (PDB ID 6NCO) [39] was downloaded from the Protein Data Bank [40]. Water molecules and the ligand were removed. A dimer structure (apoE4-NTD_2_) was also generated from the crystal mates of this structure with PyMOL 2.3 [41]. Hydrogen atoms were added with the H++ web server [42] at pH 7.0, with all other settings at their defaults. Their positions were optimized to remove clashes in AMBER, using the ff19SB force field and the GBn implicit solvent model (*igb* = 7) [43,44].

To lower the cost of the subsequent optimizations, the receptor was truncated to the residues within 12 Å of the ligand in the crystal structure. The selection was extended to fill single-residue gaps in the sequence, and the truncated chain ends were capped with acetyl groups at the N-terminal side and N-methyl groups at the C-terminal side. The hydrogen atoms of residues within 8 Å of the ligand in the crystal structure were defined as flexible, and they were the only protein atoms allowed to move during subsequent optimizations.

To define the SQM score limit, the eight compounds with NMR-measured apoE4 affinities reported by Petros *et al*. [39] were processed with the protocol described below on both the monomer and the dimer. The apoE4-NTD monomer was selected for the subsequent screening because the SQM scores for the eight reference compounds correlated better with their NMR affinities (log_10_*K*_D_) (*R* = 0.80) than for the apoE4-NTD_2_ dimer (*R* = 0.64; Supplementary Table S1).

##### Docking and initial geometry optimization

Poses were generated with PLANTS [45]. The docking center was set to the geometric center of the ligand in the crystal structure, and the binding-site radius was 10 Å. The number of poses was set to a minimum of 250 per ligand and 25 per rotatable bond. The poses were clustered at a root-mean-square deviation (RMSD) cutoff of 1 Å.

##### Molecular mechanics filtering

A further round of MM optimization was performed in implicit solvent (*igb* = 7) so that the poses reflect the presence of water. This step accounts for the desolvation and deformation of the ligand and the protein during scoring, with deformation of the protein limited to its flexible hydrogen atoms. The MM score was calculated as

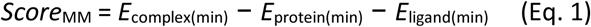

Poses were filtered in two steps. The first step removed physically implausible poses. A pose was rejected if its deformation energy exceeded 5 kcal/mol. This energy is the penalty paid by the ligand and the flexible protein hydrogen atoms as they move from their respective energy minima to the geometry found in the complex, and it excludes poses that are favorable only because they strongly distort the ligand or clash with the receptor. A pose was also rejected if its complex energy was more than 10 kcal/mol above that of the lowest-energy pose of the same ligand, which excludes arrangements that are clearly less stable than the best one found. In the second step, the MM score of the remaining poses was evaluated, and only ligands with an MM score below −10 kcal/mol advanced to SQM scoring. Because Eq. 1 yields negative values for favorable binding, this cutoff removed ligands without favorable interactions before the more expensive SQM step.

##### Semi-empirical quantum-mechanical scoring

The retained poses were rescored at the SQM level, an approach that performs well in both native pose recognition and affinity ranking [46,47]. All SQM calculations used the PM6-D3H4X method in the COSMO implicit solvent (*ε* = 78.4) with the MOZYME linear-scaling algorithm of MOPAC [48–50].

Each complex was optimized with fully flexible ligand atoms. Only the flexible hydrogen atoms of the protein were allowed to move, and all other protein atoms were frozen. The in-solution reference energy of the ligand, *E*_ligand,min_, was obtained from the ligand extracted from the optimized complex and freely optimized at the same SQM level in the COSMO implicit solvent, starting from its bound geometry.

The binding score was obtained from the energies of the optimized complex (*E*_complex_) and of the receptor structure with the lowest energy among all optimized complexes of the screening (*E*_protein,min_):

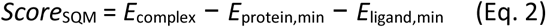

Each compound was ranked by its most negative score among the retained poses.

#### Classic MD simulations of dimeric apoE-NTD_2_

##### System preparation

The three-dimensional structure of LA was constructed in its expected protonation state at pH 7.4 (deprotonated carboxylic acid) and minimized using Avogadro 2 [51]. A minimization step was performed on this structure using the Auto Optimization Tool in Avogadro, with the UFF force field and the steepest-descent algorithm [52]. The resulting structure was optimized in vacuum with density functional theory (DFT) at the B3LYP/6-311G(d,p) level of theory, using Gaussian 09 [53]. Gas-phase calculations were chosen to align with standard force-field development protocols and to implicitly account for condensed-phase polarization [54,55]. The *antechamber* module of AmberTools 16 [43] was used to derive the Restrained Electrostatic Potential (RESP) charges of the ligand by fitting the electrostatic potential derived from the Gaussian output files and generating the PDB, MOL2, and PREPI files, and *parmchk2* was employed to generate the parameter modification file (FRCMOD).

The crystallographic structures of apoE3-NTD and apoE4-NTD (residues 22–165) were obtained from the RCSB Protein Data Bank (PDB ID 1BZ4 and 8AX8, respectively) [17,40]. PyMOL 2.3 [41] was used to obtain the T- or V-shaped dimers (apoE3-NTD_2_ and apoE4-NTD_2_, respectively) from the crystallographic mates generated using the symmetry information contained in the original PDB files. The horizontal and vertical protomer chains of the dimers were renamed as A and B, respectively (Figs. 1C–1D). The crystallographic water molecules were maintained. The High Throughput Molecular Dynamics (HTMD v3) [56] package was used to protonate the protein at pH 7.4 using PROPKA 2.0 [57]. An in-house Python script, coupled with HTMD, was then used to randomly position 10 LA molecules on a surrounding sphere, ensuring a distance of at least 5 Å from all protein atoms and at least 10 Å between them. This resulted in initial distances between the LA molecules and the protein ranging from 5.6 to 37.1 Å.

The *tLEaP* program of AmberTools 16 was used to prepare the topology and coordinate files for all the systems. For that, the AMBER force field ff14SB [44] was explicitly selected to describe the protein, as it is highly optimized for maintaining the structural integrity and stable secondary structure of well-folded globular domains like the apoE-NTD_2_ helical bundle. This was used along with the previously compiled PREPI and FRCMOD parameter files for the ligand. Na^+^ and Cl^-^ ions were added to neutralize the system and achieve a 0.10 M concentration of NaCl salt, and a rectangular box of OPC3 [58] water molecules with the edges at least 10 Å away from the LA atoms was added.

##### Equilibration and production dynamics

The molecular dynamics (MD) simulations were performed using PMEMD.CUDA [59,60] module of AMBER 16 [43]. In total, five minimization steps and twelve equilibration dynamics steps were performed prior to the production MD. The first four minimization steps, composed of 2,500 cycles of steepest descent followed by 7,500 cycles of conjugate gradient, were performed as follows: (i) in the first one, all the atoms of the protein and ligand were restrained with a 500 kcal·mol^-1^·Å^-2^ harmonic force constant; (ii) in the following ones, only the backbone atoms of the protein and heavy atoms of the ligand were restrained, respectively, with 500, 125, and 25 kcal·mol^-1^·Å^-2^ force constant. A fifth minimization step, composed of 5,000 cycles of steepest descent and 15,000 cycles of conjugate gradient, was performed without any restraints. The subsequent MD simulations employed periodic boundary conditions, the particle mesh Ewald method for treatment of long-range interactions beyond the 10 Å cutoff [61], the SHAKE algorithm [62] to constrain the bonds involving the hydrogen atoms, the Berendsen barostat [63] at 1 bar, the Langevin thermostat with a collision frequency of 1.0 ps^-1^, and a time step of 2 fs. Equilibration dynamics were performed in twelve steps: (i) 20 ps of gradual heating from 0 to 310 K under constant volume, with initial atomic velocities assigned from a Maxwell-Boltzmann distribution using a pseudo-random seed (*ig* = -1), while restraining the protein and ligand atoms with a 200 kcal·mol^-1^·Å^-2^ harmonic force constant; (ii) ten MD runs of 400 ps each, at constant pressure (1 bar) and constant temperature (310 K), while gradually decreasing the restraints on the backbone atoms of the protein and heavy atoms of the ligand with harmonic force constant of 150, 100, 75, 50, 25, 15, 10, 5, 1, and 0.5 kcal·mol^-1^·Å^-2^; (iii) 400 ps of unrestrained MD under the same conditions as the previous restrained MDs. The energy and coordinates were saved every 10 ps. Production MD simulations were run for 2 *µ*s per replica using the parameters from the final equilibration step, with four independent replicas performed for each system. To ensure independent sampling across the four replicas, the Langevin thermostat was initialized with a pseudo-random seed (*ig* = -1). To optimize computational workflow and data safety, the production phase was executed as sequential 20 ns chunks, with coordinates and velocities continuously restarted from the preceding segment. Trajectories were subsequently processed using the *cpptraj* [64] module of AmberTools 16. Solvent molecules and ions were stripped, and frames were aligned to their respective crystal structures by minimizing the C*α* RMSD of chain B, excluding the 5 flexible N- and C-terminal residues. Per-residue backbone root mean square fluctuations (RMSF) and B-factors, and total C*α* RMSD values were subsequently calculated.

##### Preparation and simulation of apoE-NTD2 dimers with 85 LA

To construct the apoE-NTD_2_ dimers complexed with 85 LA molecules, the final frame from each of the four 10-LA apoE-NTD_2_ replicas for each apoE variant was extracted using *cpptraj*, with solvent molecules and ions removed. The HTMD v3 package, combined with an in-house Python script, was then used to add 75 additional LA molecules to a sphere with a minimum distance of 5 Å from any protein atom and at least 5 Å away from each other (Fig. 2A). Topology and coordinate files for all systems were prepared with *tLEaP*, applying the ff14SB force field for the protein and PREPI and FRCMOD parameter files for the ligand. Systems were neutralized with Na⁺ ions and solvated in a rectangular box of OPC3 water molecules extending at least 10 Å from the outermost LA atoms. In contrast to the 10-LA systems, no additional NaCl was included. The 85 LA carboxylate anions and their neutralizing Na⁺ ions intrinsically provide a high ionic environment (yielding effective ionic strengths of 0.04–0.05 M). Additionally, because the starting box volumes differed among the four replicas, standardizing to 0.10 M NaCl would require varying numbers of salt ions per replica, introducing unnecessary heterogeneity in the solvent parameters. Given that the 85-LA systems contained more than twice as many atoms as the 10-LA setups, hydrogen mass repartitioning (HMR) was applied to improve computational efficiency. Using the *ParmEd* module [65] included in AmberTools 16, solute hydrogen masses were repartitioned with a scaling factor of 3, and the reallocated mass was subtracted from the bonded heavy atoms to conserve the total system mass [66]. By dampening high-frequency hydrogen motions, this repartitioning permitted a stable integration time step of 4 fs during production MD simulations. Each 85-LA apoE-NTD_2_ system was equilibrated and simulated for 2 *µ*s using the same protocols described above for the 10-LA apoE-NTD2 systems, except for the time step. The energy and coordinates were saved every 10 ps. The continuous trajectories were concatenated and post-processed as described above.

**Figure 2.**
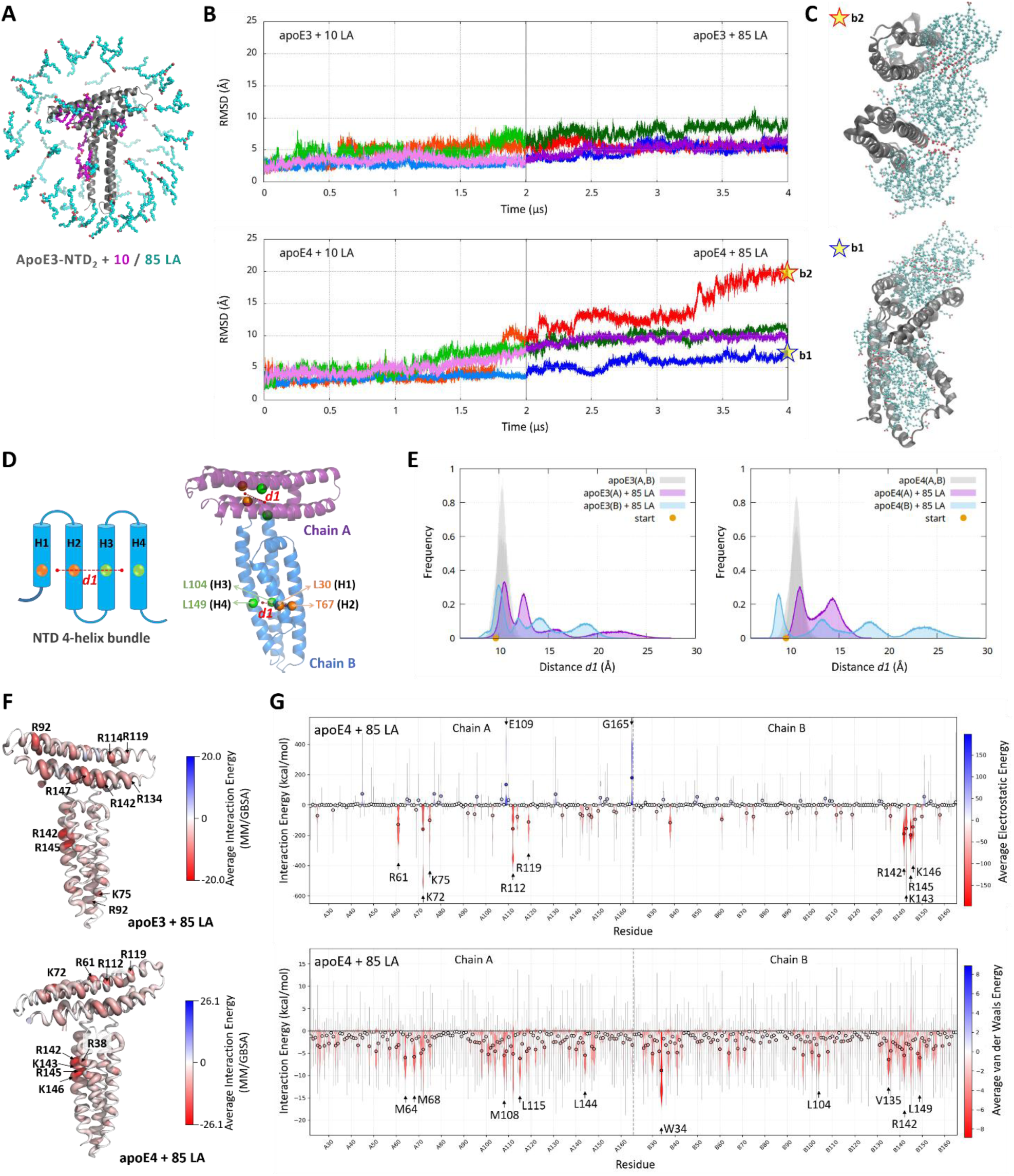
Results obtained from MD simulations of dimeric apoE-NTD_2_ with LA. A) Representative starting structure of apoE3-NTD_2_ with 85 LA molecules, first simulated with 10 LA molecules (magenta balls), and subsequently with newly added 75 LA molecules (cyan balls). **B) Time evolution of the RMSD** of protein C*α* atoms in four MDs of apoE3-NTD_2_ (top) and apoE4-NTD_2_ (bottom), in the presence of 10 LA (0–2 *μ*s; light-colored lines) and 85 LA molecules (2–4 *μ*s; dark-colored lines). The stars marked as b1 and b2 represent the endpoints of MDs in the same colors illustrated in C. **C) Representative snapshots extracted from the endpoints of two MDs of apoE4-NTD_2_ with 85 LA**, corresponding to b1 and b2 marked in B. The protein is represented by the grey cartoon, and LA by cyan ball-and-stick. D) Inter-hairpin distance *d1* (dashed red line) in the NTD four-helix bundle (H1–H4), illustrated on a cartoon and on the apoE3-NTD_2_ structure; *d1* monitors the separation between the midpoints (smaller red spheres) of the helical hairpins H1–H2 (defined by the C*α* atoms of L30 and T67; orange spheres) and H3–H4 (C*α* atoms of L104 and L149; green spheres). Chains A and B are colored purple and blue, respectively. E) Distribution of distance *d1* during MDs of apoE-NTD_2_ with 85 LA, for apoE3-NTD_2_ (left) and apoE4-NTD_2_ (right). The purple and blue lines and shadings represent the *d1* distributions in chains A and B of apoE-NTD_2_ in the presence of LA, respectively, colored as in D. The respective *d1* distributions in the absence of ligands (free apoE-NTD_2_) [17] are shown as the grey regions for both chains. *d1* in the crystal structures are indicated by the orange circles on the x-axis. **F) Average MM/GBSA interaction energies** between LA and the apoE-NTD_2_ residues, for MDs of apoE3-NTD_2_ (top) and apoE4-NTD_2_ (bottom), in the presence of 85 LA, mapped on the respective structures. The ten residues with the strongest interactions are labeled. **G) Linear interaction energy** between LA and the apoE4-NTD_2_ residues during MDs with 85 LA, with the respective electrostatic (top) and van der Waals components (bottom). The violin plots are colored by average energy (indicated by the colored circles). The ten residues with the strongest interactions are labeled. For finer details, see Supplementary Figs. S6–S7. The energy scales are symmetric and based on the maximum absolute interaction, with negative (favorable) energies colored red and positive (unfavorable) energies colored blue.

##### Post-processing of MDs

For ensemble-level analyses, the different replicas for each system were concatenated into a single trajectory using *cpptraj*. Each frame was aligned to its respective crystal structure by minimizing the C*α* RMSD of chain B, excluding the 5 flexible N- and C-terminal residues. Concatenated trajectories were visualized using PyMOL 2.3.2 [41] and VMD 1.9.1 [67]. *Cpptraj* was used to calculate per-residue backbone RMSF and B-factors, C*α* RMSD values, radius of gyration (*R*_g_) and specific distances and angles across the combined ensembles.

#### Adaptive sampling MD simulations of monomeric apoE-FL

##### System preparation

The three-dimensional structure and CHARMM-compatible topology parameters for LA were obtained from CHARMM-GUI (https://www.charmm-gui.org/ [68]; file *toppar_all36_lipid_detergent.str* [69]).

The three-dimensional structure of full-length apoE3-FL bearing five mutations (F257A/W264R/V269A/L279Q/V287E) was obtained from the RCSB Protein Data Bank [54] (PDB ID 2L7B). This NMR-derived structure consists of a 20-model ensemble. The structures of wild-type apoE3-FL and apoE4-FL were generated via homology modeling on the SWISS-MODEL web server [70,71], using their respective FASTA sequences and Model 1 of the apoE3 mutant structure (PDB ID 2L7B) as a template.

The following steps were performed using the HTMD v3 package and scripts. The apoE-FL protein was protonated with PROPKA 2.0 at pH 7.4. Each protein was simulated with an excess of LA ligands. Using a Python script in the HTMD preparation protocol, each system was prepared by adding 85 LA molecules randomly placed on a sphere, with a minimum distance of 3 Å from any protein atom and at least 5 Å apart. The system was then solvated with the solvate module of HTMD with a rectangular box of TIP3P water molecules, with the edges at least 15 Å away from the ligand atoms. Na^+^ and Cl^-^ ions were added to neutralize the system’s charge and achieve a final salt concentration of 0.1 M. The topology of the system was built using the *htmd.builder.charmm* module of HTMD, with the modified CHARMM36m [72] force field and the parameters for the modified mTIP3P [73] solvent model and the respective parameters for the ligand. Unlike the stably folded apoE-NTD_2_ dimers, full-length apoE-FL contains a highly flexible hinge and a dynamic CTD. Consequently, we selected the CHARMM36m/mTIP3P combination, which is specifically parameterized to prevent the artificial over-compaction of intrinsically disordered and multidomain proteins [72]. This combination has been previously validated for simulating apoE-FL alone and in the presence of small molecules [17,18].

##### Equilibration and production dynamics

Each system was equilibrated using the *Equilibration_v3* module of HTMD. It was first minimized using the conjugate-gradient method for 500 steps. Then, the system was heated to 310 K and minimized as follows: (i) 500 steps (2 ps) of NPT thermalization with the Berendsen barostat with 1 kcal·mol^-1^·Å^-2^ constraints on all heavy atoms of the protein, (ii) 1,250,000 steps (5 ns) of NVT equilibration with Langevin thermostat and the same constraints, and (iii) 1,250,000 steps (5 ns) of NVT equilibration with the Langevin thermostat without any constraints. During the equilibration simulations, holonomic constraints were applied on all hydrogen-heavy atom bond terms, and HMR was applied (scaling factor of 4), enabling a 4 fs time step [66,74–76]. The simulations employed periodic boundary conditions, using the particle mesh Ewald method for the treatment of interactions beyond a 9 Å cut-off, and the smoothing and switching of van der Waals interactions were performed for a cut-off at 7.5 Å. After the equilibration cycle, 50 ns production MD runs were started employing the same settings as the last step of the equilibration. The energy and coordinates were saved every 0.1 ns. Adaptive sampling was performed using the RMSD of the C_α_ atoms with respect to the initial structure, and time-lagged independent component analysis (*tICA*) in 1 dimension [77]. 40 epochs of 10 parallel MDs were performed for each system, corresponding to a cumulative time of 20 µs.

##### Post-processing of MDs

The adaptive sampling MDs were converted into a simulation list using HTMD v3, the water and ions were filtered out. The system was wrapped (to place all the molecules back into a single periodic simulation box), and unsuccessful MDs shorter than 50 ns were omitted. *ParmEd* of AmberTools 16 was used to convert the CHARMM topologies to AMBER topologies. *Cpptraj* was used to concatenate the trajectories of each system chronologically, center the protein, align the snapshots by fitting the C_α_ atoms of the most stable NTD residues 30–150, save the combined trajectory as a single file for further analysis, and calculate per-residue backbone B-factors, C_α_ RMSD, angles, and distances over the ensemble.

##### Secondary structure analysis

The *do_dssp* module of GROMACS v5.1 [78], patched with DSSP 3.0 [79], was used to compute secondary structure for each snapshot of the combined trajectories of the apoE-FL variants, yielding the total secondary content over the respective adaptive MD simulations.

An in-house Python script that applies DSSP 3.0 was used to calculate per-residue secondary structure elements for an ensemble of 10 ns-spaced snapshots (every 100^th^ frame) from simulations of the apoE-FL variants. The analyzed snapshots were subsequently grouped into 400 different bins (corresponding to the number of individual, all-equally-long MDs concatenated in the analyzed one). The average secondary structure type content values were calculated for each bin, and the dispersion of each secondary structure type value was reported as the standard error of the mean (as a proxy for the certainty of the content value calculated for that particular secondary structure type).

#### Interaction energy calculations

Molecular mechanics/generalized Born solvent accessible surface area (MM/GBSA) calculations [80,81] were used to quantify the mean interaction energies between each protein residue and the LA molecules across the combined MD ensembles. The *ante-MMPBSA.py* module [80] of AmberTools 14 [82] was used to convert the original topology of the system, remove all the waters and ions, specify the Born radii as *mbondi3*, and generate the corresponding topology file to be used in the MM/GBSA calculations. Parallel MM/GBSA calculations were performed using *MMPBSA.py.MPI* [80] module of AmberTools 14 on every 100^th^ or 10^th^ frame of the concatenated trajectories of the apoE-NTD_2_ dimers and apoE-FL, respectively (corresponding to 1 ns frame intervals). The Generalized Born calculations were carried out using the GB-Neck2 implicit solvent model (*igb* = 8) at an ionic strength of 0.1 M (*saltcon* = 0.1), with the nonpolar solvation energy estimated via the LCPO algorithm [83]. Pairwise energy decomposition was enabled (*idecomp* = 4 in the *&decomp* namelist) to extract all individual energy components across all residues in the standard per-residue summary format (*dec_verbose* = 0).

The Linear Interaction Energy (LIE) [84] calculations were performed to evaluate per-residue interaction energies between the protein and LA molecules, decomposed into electrostatic and van der Waals components, across the apoE-NTD_2_ dimer and apoE-FL simulations. Using *cpptraj*, LIE components were calculated on every frame of the concatenated trajectories of the apoE-NTD_2_ dimers and apoE-FL (10 ps and 100 ns intervals, respectively).

### Experimental validation

#### Sample preparation of apoE-NTD

*E.coli* BL21-DE3 cells transformed with pnEA encoding (His)_6_-thioredoxin-(3C protease cleavage site)-ApoE4(1–203) were grown in 4 L M9 minimal salt medium (for 1 L of M9 culture medium: 12.8 g Na_2_HPO_4_ 3 g KH2PO_4_ 0.5 g NaCl 1 mM MgSO_4_ 100 μM CaCl_2_ 10 μM ZnCl2 1 μM FeCl_2_ 50mg/L ampicillin 10 mL, 100× MEM vitamin mix (Sigma-Aldrich M6895) 2 g D-glucose-13C6(Cortecnet CC860P10) 1 g 15NH_4_Cl (CN80P10). At OD_600_ = 0.6-0.8, protein production was induced with 0.5 mM IPTG, followed by an overnight incubation at 20 °C. Cells were resuspended in 10 mM Tris, 400 mM NaCl, 5 mM imidazole, pH = 7.5, sonicated, and centrifuged at 21,000 g for 1 h at 4 °C. The supernatant was mixed with TALON metal affinity resin (Clontech Laboratories), and the resin was washed with buffer using a gravity column. 3C protease was mixed with resin and incubated overnight at 8 °C under gentle shaking. ApoE was eluted on a gravity column and injected onto a HiLoad Superdex 200 pg 16/600 (GE Healthcare) equilibrated with 20 mM sodium phosphate, pH = 7.4. Collected fractions were analyzed by SDS-PAGE and protein concentration was assessed by absorbance at 280 nm, assuming a molar extinction coefficient of 27,960 M^-1^cm^-1^ (Expasy ProtParam). Proteins were flash-frozen in liquid nitrogen and stored at -80 °C.

#### Sample preparation of apoE-FL and LA

Lyophilized recombinant full-length apoE3-FL and apoE4-FL (Peprotech®, Thermo Fisher Scientific) were dissolved in buffer C (10 mM Tris base + 50 mM sodium chloride, pH 7.5). The concentrations of apoE3-FL and apoE4-FL were determined before each experiment by absorbance measurements at 280 nm using an extinction coefficient of 44,460 M^-1^·cm^-1^ (NanoDrop, Thermo Fisher Scientific).

Sodium salt of linoleic acid (LA; SpinChem, Czech Republic, CAS 822-17-3) was dissolved in absolute methanol (≥ 99.95 % purity) to a 300 mM stock. This stock was further diluted in methanol to 30 mM, 3 mM, 2 mM, 300 µM, 50 µM, and 30 µM concentrations. Appropriate volumes from prepared stocks were transferred into tubes to achieve the desired LA:apoE-FL stoichiometries in the final samples. LA was further dried under reduced pressure using a vacuum pump (Carl Roth, Germany) until complete evaporation of the methanol, for 3 h. The dried LA was then rehydrated in buffer C, vortexed (5 s), spun (5 s), sonicated in an ultrasound bath (Elma Ultrasonic, Germany) for 3 min, vortexed (5 s), and spun (5 s) again. Finally, apoE3-FL or apoE4-FL was added to a final concentration of 30 μM (except for control samples containing LA alone, without apoE).

#### Nuclear Magnetic Resonance (NMR)

^15^N-/^13^C-labeled apoE4(1–203), prepared as described above, was used as a close proxy for apoE4-NTD in all NMR experiments. Data were acquired either on: (1) a 600 MHz (^1^H frequency) Avance NEO NMR spectrometer with a 5 mm quadruple-resonance (^1^H, ^31^P, ^13^C, ^15^N) inverse cryoprobe, or (2) a 950 MHz Avance NEO NMR spectrometer with a 5 mm triple-resonance (^1^H/^19^F, ^13^C, ^15^N) inverse cryoprobe. Both spectrometers had cooled ^1^H and ^13^C preamplifiers and were part of the Josef Dadok NMR centre, CEITEC, Brno, Czechia.

All experiments were performed at 37 °C. Samples were adjusted to 10% (v/v) D_2_O to perform lock and shim. Details of the experiments for fingerprint assignment are given in Supplementary Table S2, along with protein concentrations and other relevant parameters. All pulse programs are from Bruker’s pulse sequence library. LA in water was directly added to the NMR tube from a thoroughly vortexed 400 mM LA solution. For CSP measurements, 90 *μ*M of protein was used (100 *μ*M + 10% D_2_O), without and with a 1:1 molar ratio of LA. Spectra were processed on TopSpin 4.5.0 and analyzed using Poky [85], using chemical shifts of a truncated apoE4 at pH = 3 from the Biological Magnetic Resonance Bank (BMRB entry 51123) [86] as reference, and HNCA, CBCA(CO)NH, HNCO, HN(CA)CO, and ^1^H-^1^H-^15^N HMQC-NOESY spectra. CSP was computed as described previously [87], assuming a monomeric state. Chemical shifts and CSP are provided in Supplementary Table S3.

#### Tryptophan Emission Fluorescence and data analysis

The samples containing LA alone or apoE3-FL and apoE4-FL mixed with various LA concentrations were excited at a wavelength of 280 nm, and the Trp fluorescence emission spectrum was measured from 305 to 450 nm using a FluoroMax Plus (Horiba Scientific and Analytical Instruments, USA). Slit widths of 2 nm for excitation and 5 nm for emission were used. Experiments were performed in three biological replicates, each consisting of three technical replicates per sample.

Concentration-dependent Trp fluorescence spectra were analyzed by singular value decomposition (SVD) using KinTek Explorer 8.0 (KinTek Corporation, USA) [88]. SVD identified two significant eigenvalue–eigenvector pairs, corresponding to the spectral contributions of free apoE-FL and the apoE-FL–LA complex. The amplitude vectors, scaled by their singular values to account for relative significance, were globally fit to a minimal single-step binding model (apoE-FL + LA ⇌ apoE-FL–LA). Fitting was performed using nonlinear regression, based on numerical integration of the rate equations, to obtain equilibrium dissociation constants (*K*_D,app_) for the apoE-FL–LA complex. Parameter robustness was evaluated by confidence contour analysis, with upper and lower bounds determined from χ² thresholds at the 0.95 confidence level.

#### Attenuated Total Reflectance coupled with Fourier Transform Infrared Spectroscopy (ATR-FTIR)

ATR-FTIR absorbance spectra of the prepared samples containing apoE3-FL or apoE4-FL titrated with LA were measured over the wavenumber range 4,000-400 cm^-1^ with a resolution of 4 cm^-1,^ yielding 120 scans per spectrum using a Bio-ATR II module (Bruker Optik GmbH, Germany). The temperature during the measurements was stabilized at 25 °C by a heating circulator (Huber, Germany). Two biological replicates per dataset, each containing two technical replicates of each sample, were measured. Obtained spectra were cut to the region 1,800–1,200 cm^-1^, capturing the Amide I and Amide II peaks, then baseline-corrected, averaged, and smoothed in the OPUS 8.7 software (Bruker Optics, USA).

#### Static Light Scattering (SLS), Dynamic Light Scattering (DLS), and data analysis

Prepared samples containing apoE3-FL or apoE4-FL, mixed with various LA concentrations, were incubated at 4 °C for 30 min, then loaded into glass capillaries and measured. Before each measurement, the capillaries were sealed with glue to prevent evaporation. SLS and simultaneous DLS were measured using Prometheus Panta (NanoTemper Technologies, Germany) in the isothermal scan mode at 37 °C for 24 h. Three biological replicates were performed, while each sample was measured in technical triplicate.

SLS kinetic data acquired for apoE3-FL and apoE4-FL in the presence of varying concentrations of LA were globally fitted by numerical integration using KinTek Explorer (KinTek Corporation, USA). The experimental data were analyzed using a kinetic model comprising primary nucleation and aggregate elongation. The model incorporated reversible interaction of LA with both monomeric apoE-FL and the aggregation nucleus, enabling global estimation of the corresponding equilibrium inhibition constants *K*_i,N_ and *K*_i,e_, respectively, together with the kinetic parameters of the aggregation pathway, the apparent association constant for nucleus formation (*K*_N_) and elongation rate constant (*k*_e_). Confidence limits for the derived kinetic parameters and equilibrium constants were established using FitSpace analysis within KinTek Explorer. This method utilizes rigorous χ^2^ error-surface profiling to define asymmetric lower and upper boundaries for each parameter.

The cumulant radius from DLS was analyzed to determine the average particle size in the sample. The first 30 min of the experiment, for each sample from three biological replicates, were averaged.

#### Preparation of ApoE-FL aggregates and Transmission Electron Microscopy (TEM)

30 µM apoE3-FL or apoE4-FL was incubated in a mixture without and with 3,000 µM LA in a 384-well plate (bottom transparent) for 24 h at 37 °C in a CLARIOstar Plus microplate reader (BMG Labtech, Germany). Copper grids with a carbon film for electron microscopy were prepared by glow discharge in a plasma cleaner (Gatan Solarus II, AMETEK, Germany) for 30 s using oxygen and hydrogen gases. 4 µL of each sample, diluted to a final apoE-FL concentration of 15 µM, was loaded onto individual discharged grids. The excess sample was gently blotted using filter paper after a 30 s incubation. The grids were covered with 2% uranyl acetate. Excess solution was removed immediately, and the grids were again covered with 2% uranyl acetate for 30–45 s incubation. Finally, the grids were dried for 15 min. Visualization of the samples was performed using the electron microscope Talos F200C (Thermo Fisher Scientific, the Czech Republic) at an objective magnification of 96,000×.

#### Use of large language models

Gemini (Google) and Claude (Anthropic) were used for language editing, stylistic polishing and proofreading of the manuscript drafts. The authors take full responsibility for the final content of the publication.

## Results

### Virtual screening

Linoleic acid (LA) was identified in a virtual screening of the compounds annotated in the mouse brain metabolome atlas [35]. The screening targeted the small cavity of the monomeric apoE4-NTD that was previously exploited by a structure stabilizer [39]. Docked poses were refined and rescored with a hierarchical protocol that combines molecular mechanics (MM) and semi-empirical quantum-mechanical (SQM) calculations. LA obtained an SQM score of −35.1 kcal/mol, which is below the −30 kcal/mol limit. This limit comes from a reference calculation on the eight compounds with NMR-measured apoE4 affinities (*K*_D_ = 5 to 900 µM) reported by Petros et al. [39]. They were scored on apoE4-NTD with the same protocol, and the weakest binder (*K*_D_ = 900 µM) reached −30.6 kcal/mol (Supplementary Table S1).

Docking alone cannot show whether LA associates with apoE at other sites or how it affects the protein structure. The MD simulations described below address these questions.

### MD Simulations

#### Simulations of dimeric apoE-NTD_2_ with LA

Here, we performed classical molecular dynamics (MD) simulations with T-shaped dimer apoE3-NTD_2_ and ca. 30° tilted V-shaped dimer apoE4-NTD_2_ (Figs. 1C–1D) in the presence of LA. An initial set of MDs was carried out in four replicas of 2 *μ*s (with a total cumulative time of 8 *μ*s), at a stoichiometry of 1:10 apoE-NTD_2_:LA (Fig. 2A). This ratio was chosen because some of our experimental results showed effects on apoE with LA concentrations equal to or above this stoichiometry. We added LA to the solvent, randomly positioned at distances of 10 Å from apoE-NTD_2_ to prevent biases in their first interactions. We observed the rapid formation of smaller or larger LA clusters containing up to 7 molecules, and their binding to different sites of the protein surface (Supplementary Fig. S1A). The protein remained relatively stable throughout most of the different MD replicas, with most of the snapshots showing root mean square deviation (RMSD) of C*α* atoms below 7 Å, and slightly higher for apoE4-NTD_2_ than apoE3-NTD_2_ (Figs. 2B and Supplementary Fig. S2). While RMSD values around ca. 3 Å are due to a wobbling in the tilt of the dimers, values around 5 Å and higher also reflect a distortion of the NTD-helix bundle. Values above 8 Å indicate the T/V-shaped dimers are disrupted, and their interface is compromised (e.g., apoE4-NTD_2_ + 10 LA, red curve in Fig. 2B). Unexpectedly, some LA molecules started penetrating this helix bundle in both chains of the dimers (Supplementary Fig. S1B). This effect was enhanced by the clustering of LA, which acted synergistically to perforate the helix bundle, partially splitting the helix hairpins H1–H2 and H3–H4 that form the NTD. This observation was rather surprising, as the NTD remained stable in all our previous simulations carried out with any apoE variants, either in their monomeric or dimeric forms, and alone or in the presence of small molecules [17,18]. A closer look at the helix bundle shows that LA induced a significant deformation by widening the distance between the two helix hairpins in NTD (H1–H2 and H3–H4), in comparison with simulations in the absence of LA (Figs. 2D and Supplementary Fig. S3). This occurred in both monomers and in both apoE isoforms. The distortion of the helix bundle was more extensive in apoE4-NTD_2_ than in apoE3-NTD_2_.

To mirror the upper stoichiometric limit evaluated experimentally (1:100 apoE:LA) and model scenarios of high local fatty acid density (such as those at lipid droplet or membrane interfaces), we increased the system to 85 LA molecules per apoE-NTD_2_ dimer by adding 75 additional molecules into the final coordinates of the previous 1:10 MD replicas (Fig. 2A). These new systems were simulated for another 2 µs each (also with a cumulative time of 8 *μ*s). The LA molecules formed large clusters, which enhanced their interactions with apoE-NTD2 and further extended the distortion of the protein that had begun in the previous set of MDs. Consequently, there was a clear increase in the RMSD of the C_α_ atoms in all the replicas, both with apoE3-NTD_2_ and apoE4-NTD_2_, but more pronounced in apoE4-NTD_2_ (Figs. 2B–2C and Supplementary Fig. S2). Concomitantly, the helix bundles swelled further and the internal distance between the helices increased significantly (Figs. 2C, 2E and Supplementary Fig. S3). Interestingly, the dimers did not dissociate completely in any of the replicas, unlike what was observed before with small molecules like tramiprosate, 3-sulfopropanoic acid or taurine [17,18]. In fact, the dimer changed from a T-shaped to a parallel-shaped dimer only in one MD replica with apoE4-NTD_2_, the one showing the highest RMSD values, while LA clusters interacted with its interface (Figs. 2B–2C, b2 marks).

To better understand the binding regions and mechanisms, we analyzed the MD trajectories in more detail and computed the energetic contributions between LA and apoE-NTD_2_ using linear interaction energy (LIE) and molecular mechanics/generalized Born surface area (MM/GBSA). When analyzing the global averages (Supplementary Table S4) and sequential chunks of the concatenated trajectories (Supplementary Fig. S4), the cumulative LA–apoE-NTD_2_ interaction energy frequently trended stronger for apoE4-NTD_2_ than for apoE3-NTD_2_. However, this temporal trend fluctuated considerably, and a replicate-level comparison of the independent MD runs (*n* = 4) indicates that the overall difference between isoforms is not statistically significant (*p*-value > 0.1, independent *t*-test). Despite this lack of global significance, localized interaction hotspots exhibit pronounced differences. The strongest LA interactions cluster around the positively charged heparin-binding site (ca. 136–150), the R112/R61 mutational site, and the nearby K72/K75. MM/GBSA revealed that R145 and R142 bound most strongly to LA, followed by other positively charged residues, including R38, K75, R61, R119, R92, R114, and K146 (Supplementary Fig. S5 and Table S5). Multiple hydrophobic residues, in particular W34 and L149, also interacted with the ligand, although surprisingly less intensely than their positively charged counterparts. As expected, increasing the LA concentration led to a corresponding rise in total binding energy.

LIE calculations identified the specific residues that drive the electrostatic and van der Waals components of these forces, revealing that many residues exhibit a multimodal distribution in their contacts with LA (Supplementary Figs. S6–S7). During parts of the MD runs, certain residues showed no contact, indicating the absence of LA molecules in their vicinity. Conversely, in other snapshots, the energy was stronger and distributed around one or several peaks depending on LA proximity. This structural behavior explains the large energetic variance and high standard deviations. These localized contacts were mapped onto the apoE-NTD_2_ structures (Figs. 2G and Supplementary Figs. S6–S7). The most significant differences between the apoE variants occurred at residues R112 (the mutated site), K72, K143, and R61 (near the mutation residue R112), all of which showed stronger, more favorable stabilization with LA in apoE4-NTD_2_ than in apoE3-NTD_2_. Conversely, G165 and E109 exhibited increased repulsive electrostatic energy toward LA in apoE4-NTD_2_. Regarding the van der Waals component, W34 was the primary contributor in both variants, followed by V135, L115, and L149 in apoE4-NTD_2_, whereas other hydrophobic residues, such as valines, leucines, and methionines, showed similar affinity levels.

We analyzed other structural features of apoE in the presence and absence of LA. The kink in the H3 helix was reported to be a key difference between apoE3 and apoE4 in the full-length monomers [17,89]. LA deformed H3 by shifting angle *α* (defined by the C_α_ atoms of residues 95, 106, and 117) from a nearly straight to a highly skewed angle (Supplementary Fig. S8). This effect increases at the higher LA concentration and is linked to the changes discussed above in the inter-helix bundle distance. The orientation of residue W34 is another aspect that differs between apoE3-NTD_2_ and apoE4-NTD_2_. While W34 in free apoE3-NTD_2_ adopts a perpendicular orientation to the helix bundle, with a preferred χ_1_ dihedral angle of approximately 180°, its dominant orientation in apoE4-NTD_2_ is nearly parallel, with a χ_1_ angle around 300° (Supplementary Fig. S9). The presence of LA affected the orientation of W34 in both apoE3-NTD_2_ and apoE4-NTD_2_. W34 in apoE3-NTD_2_ shifted almost completely to a χ_1_ distribution around 180°, which is the default in its crystallographic structures. In apoE4-NTD_2_, while chain A maintained its preferred native orientation around 300° (probably due to a lower degree of LA penetration), chain B also presented a highly shifted χ_1_ to values around 180°. This indicates that, upon interaction, LA induces W34 to a perpendicular orientation, with χ_1_ around 180°, in both apoE3-NTD_2_ and apoE4-NTD_2_.

#### Simulations of monomeric apoE-FL with LA

We carried out MD simulations of monomeric full-length apoE structures (herein called apoE-FL) in the presence of 85 LA molecules (Fig. 3A) for apoE3-FL and apoE4-FL, using the adaptive sampling method. The RMSD of the protein C*α* atoms was used as the adaptive metric to guide conformational sampling. This method was selected for direct comparison with previous simulations of the ligand-free apoE-FL proteins [17]. These simulations ran over multiple epochs, or generations, for a cumulative time of 20 *μ*s. The simulations reached high RMSD values, indicating large conformational changes relative to the initial NMR structures (Fig. 3B and Supplementary Fig. S10). The maximum RMSD values stabilized during the later simulation epochs, indicating that the simulations had adequately explored the accessible conformational space without continuously drifting into novel, uncharacterized states. Interestingly, the range of values was lower with LA than in the ligand-free simulations, indicating a stabilization provided by the presence of LA molecules. Moreover, the maximum RMSD was lower for apoE4-FL than for apoE3-FL (Fig. 3B). Analysis of the residue backbone root mean square fluctuations (RMSF) and B-factors observed in the MDs revealed that, as anticipated, CTD exhibited a much higher degree of flexibility than NTD, consistent with its intrinsically high dynamics [17,26] (Fig. 3C and Supplementary Fig. S11). This is partly due to the presence of multiple intrinsically disordered regions that contribute to its structural and dynamic heterogeneity, inter-domain allostery, and rapid conformational adaptation upon binding to lipids and other molecules [26,90,91]. LA stabilized both CTD and the hinge regions of apoE-FL (even at lower LA concentrations), and this effect was more pronounced on the CTD of apoE4-FL than apoE3-FL (Supplementary Fig. S11). Concomitantly, apoE-FL became more compact in the presence of LA, showing a radius of gyration (*R*_g_) distributed over a considerably lower range of values compared to the free apoE-FL simulations (Fig. 3D). As observed for apoE-NTD_2_ dimers, LA aggregated into large clusters that interacted with multiple regions in apoE-FL. These LA aggregates kept apoE-FL more tightly connected and compact than in the absence of LA, which explains the lower *R*_g_ values.

**Figure 3.**
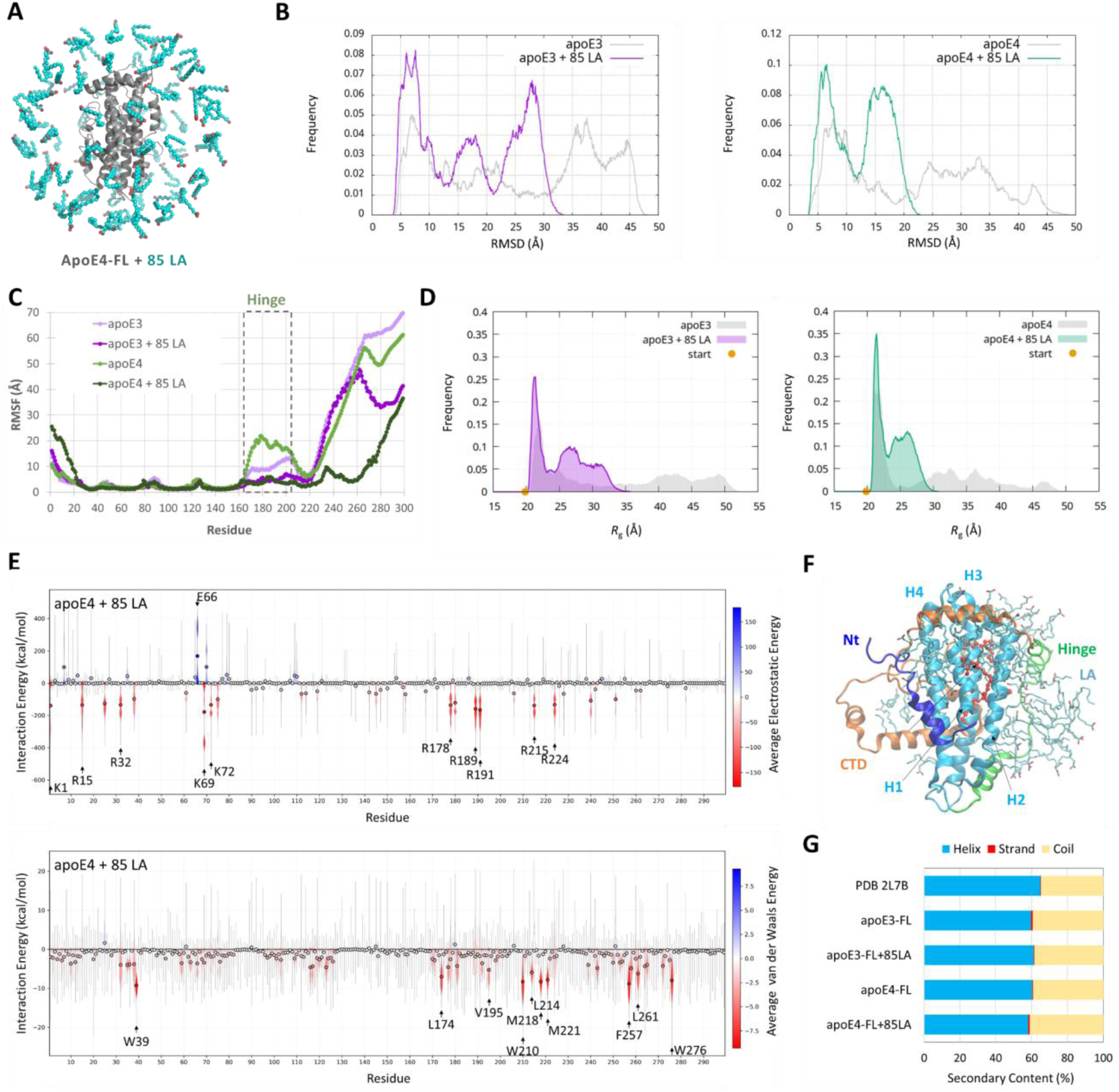
Results obtained from adaptive sampling MD simulations of monomeric apoE-FL with 85 LA. **A) Representative starting structure of modeled apoE4-FL with 85 LA molecules** placed in the solvent. **B) Distribution of the RMSD of protein Cα atoms during MDs of apoE-FL in the presence of 85 LA**, for apoE3-FL (left, purple line) and apoE4-FL (right, green lines). RMSD distributions from similar MDs of the respective apoE-FL variants in the absence of ligands (free apoE-FL) [17] are shown by the grey lines. **C) Backbone RMSF of apoE-FL residues during MDs** with 85 LA (dark colors) and without LA (light colors) [17], for apoE3-FL (purple) and apoE4-FL (green). The hinge region (∼165–205), located between NTD and CTD, is highlighted by the dashed rectangle. D) *R*_g_ distribution of apoE3-FL (left, purple line and shading) and apoE4-FL (right, green line and shading) in the presence of 85 LA, calculated for the protein backbone atoms. The respective *R*_g_ distributions in the absence of ligands (free apoE-FL) [17] are shown as the grey regions. *R*_g_ in the starting structures are indicated by the orange circles on the x-axis. **E) Linear interaction energy** between LA and the apoE4-FL residues during MDs with 85 LA, with the respective electrostatic (top) and van der Waals components (bottom). The violin plots are colored by average energy (indicated by the colored circles). The ten residues with the strongest interactions are labeled. For finer details, see Supplementary Figs. S13–S14. **F) Representative snapshot illustrating multiple binding sites** of LA (cyan sticks) on apoE4-FL (cartoons, colored and labeled as in Figs. 1A–1B). LA molecules penetrating the helix bundle are represented in red ball-and-stick. **G) Total secondary structure content of apoE-FL**, for the initial NMR structure bundle (PDB ID: 2L7B) and over the MD simulations without [17] and with 85 LA. The energy scales are symmetric and based on the maximum absolute interaction, with negative (favorable) energies colored red and positive (unfavorable) energies colored blue.

Similarly to the dimers, monomeric apoE3-FL and apoE4-FL showed minimal difference in their overall affinity for LA, as illustrated by MM/GBSA energy and LIE calculations (Supplementary Table S6 and Fig. S12). As found in the dimers, the strongest binding energy was mostly driven by arginines and other positively charged residues (Supplementary Table S7), suggesting that electrostatics are critical for the apoE-FL–LA association. LIE calculations allowed us to dissect these energies into electrostatic and van der Waals components, confirming strong, favorable contacts with multiple positively charged residues and unfavorable contacts with negative residues. Moreover, while LA seems to have interacted more strongly with CTD than with NTD in apoE3-FL, in apoE4-FL these interactions were more widespread over the different domains, as revealed by the LIE results (Fig. 3E and Supplementary Figs. S13–S14).

We also analyzed the NTD inter-hairpin distances in the apoE-FL simulations. LA induced much smaller shifts in these distance distributions than observed in the dimers (Supplementary Fig. S15), consistent with a lower degree of bundle penetration in the full-length protein. Interestingly, LA brought the inter-hairpin distances of apoE3-FL and apoE4-FL closer together, contrasting with the ligand-free simulations in which apoE4-FL exhibited wider separations than apoE3-FL. Consistent with this modest bundle expansion, LA also increased the H3 helix kink to a smaller extent than in the dimers (shifting the α angle to lower values), even though unbound apoE4-FL natively features a more kinked H3 helix than apoE3-FL (Supplementary Fig. S16). This attenuated NTD remodeling reflects both reduced LA penetration and altered access to the bundle. Because the N-terminal H0–L0 region sterically shields the H1–H4 interface in apoE-FL, LA entered mainly through the H1–H2 and H2–H3 interfaces rather than H1–H4 (Fig. 3F and Supplementary Fig. S17). Together, these factors produced a distinct local conformational response at W34 compared to the dimers (Supplementary Fig. S18).

Finally, we analyzed the secondary structures of apoE-FL during the MD simulations. Total secondary structure content changed from 65.0% helix in the initial NMR ensemble (PDB ID: 2L7B) to 58.1% in apoE4-FL with LA, with β-strand content below 1% throughout all systems (Fig. 3G). At the residue level, LA shifted the NTD of apoE4-FL towards the pattern of ligand-free apoE3-FL, decreasing helicity around H2–L3–H3 and increasing it around H3–L4. LA also reduced helicity at the start of the NTD and in the CTD (Supplementary Figs. S19–S22). Tsiolaki et al. previously predicted two amyloidogenic segments at the two termini of helix H4 (residues 132–136 and 158–162) [92]. In our simulations, minor β-strand propensities emerged in loops L3 and L5, with only L5 (residues 165–168) lying adjacent to the latter segment.

### Experimental Validation

#### Nuclear Magnetic Resonance (NMR)

To confirm computational observations, we produced a ^13^C-/^15^N-labeled truncated apoE4 containing only the 4-helix bundle and hinge (residues 1–203, apoE4(1–203)) for NMR analysis as a proxy to apoE4-NTD, and assumed from the Size-Exclusion Chromatography profile and SDS-PAGE that the protein was in a monomeric state (Supplementary Fig. S23). Single-point CSP of apoE4(1–203) with LA using Nuclear Magnetic Resonance (NMR) spectroscopy with the ^1^H-^15^N Heteronuclear Multiple Quantum Coherence (HMQC) technique provided partial validation of *in silico* observations (Fig. 4A). Additionally, we performed partial and tentative backbone assignments using HNCA, CBCA(CO)NH, HNCO, HN(CA)CO, and ^1^H-^1^H-^15^N HMQC-NOESY spectra, and computed significance thresholds using integer multiples of the standard deviation of chemical shift perturbation. We observed a clear chemical shift perturbation (CSP) in one of four tryptophan side chains (Figs. 4A–4B). The backbone peak of W34 disappears progressively upon adding LA (Supplementary Fig. S24), along with one tryptophan indole side chain N-H peak (10.3 ppm in ^1^H, 129.7 ppm in ^15^N). Moreover, this drop in the signal-to-noise ratio is specific and cannot be explained solely by protein aggregation or the presence of an LA-water emulsion. We hypothesize that this tryptophan side chain peak might correspond to the tryptophan indole N-H of W34. This observation suggests distinct conformational exchange rates between the two tryptophans engaged in interactions with LA. Other peaks appeared strongly shifted by the presence of LA, such as D35 (near W34), H140 (on the heparin-binding site), and L159, whose side chain is buried in the NTD four-helix bundle (Fig. 4C). Overall, our NMR data confirmed the presence of LA binding sites in the vicinity of tryptophans and multiple other regions of apoE-NTD, partially overlapping with the regions highlighted by the computational analyses with apoE-NTD_2_ (Figs. 2F–2G).

**Figure 4.**
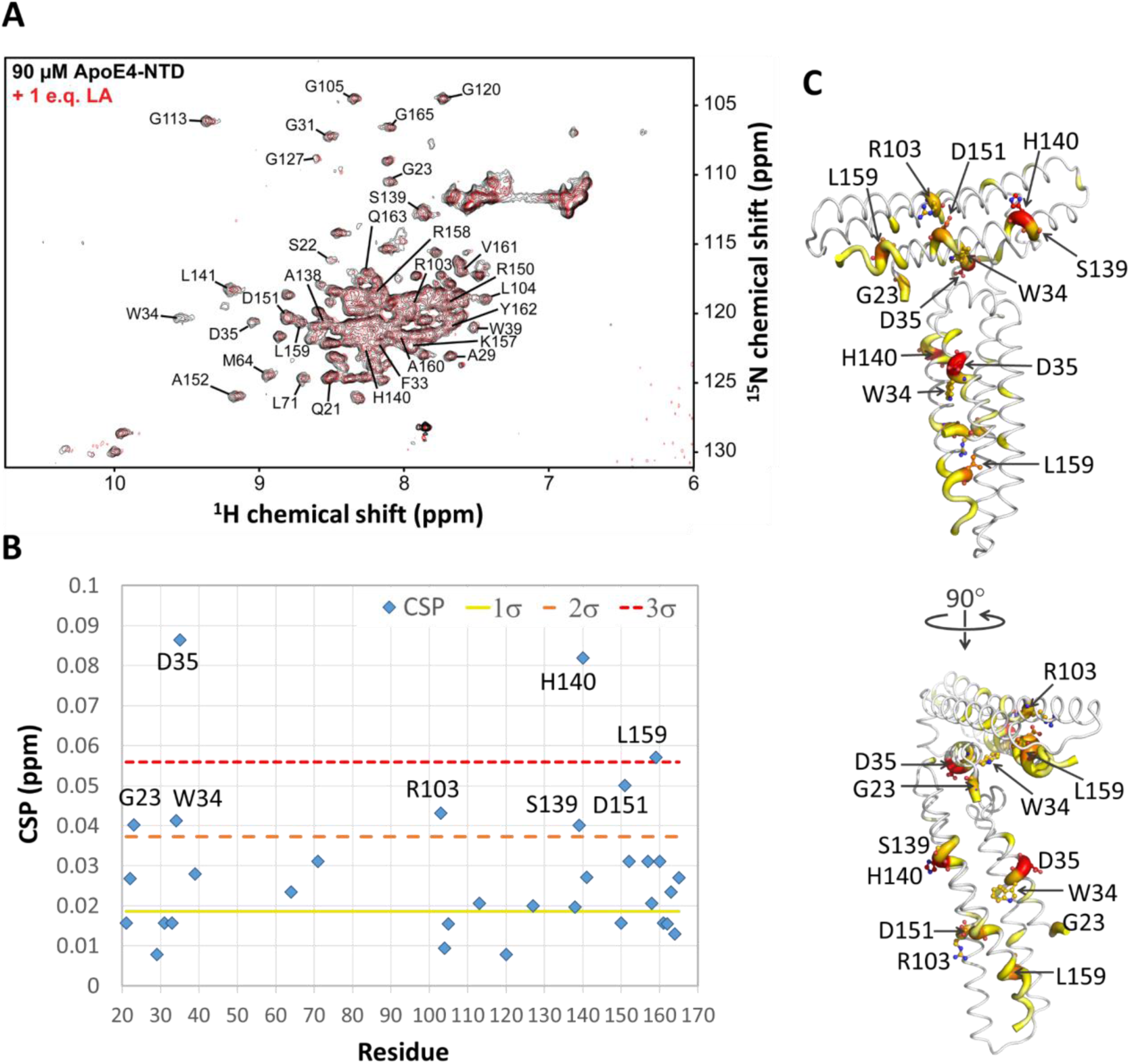
NMR fingerprint and perturbation of apoE4-NTD upon interaction with LA. **A) ^1^H-^15^N HMQC titration spectra of apoE4(1–203)** without (black) and with LA (red; 1:1 molar ratio), with the respective peak assignments. **B) Chemical shift perturbations (CSP) of apoE4-NTD by LA (1:1 ratio).** Significance thresholds are plotted as multiples of the standard deviation (*σ* = 0.0187) of all computed CSPs. **C) Representation of CSP values on the structure of apoE4-NTD_2_.** CSPs are mapped here onto the dimer to provide structural context and facilitate direct comparison with the computational models. The color temperature from yellow to red and the putty thickness increase with the CSP value; a thin white putty indicates residues for which no assignment was possible. Residues with CSP above 2*σ* are considered highly perturbed and are labeled and shown as ball-and-sticks.

#### Tryptophan-fluorescence spectroscopy

For experimental confirmation of the binding interaction between apoE-FL and LA, the tryptophan (Trp) emission spectra of non-lipidated 30 *μ*M apoE3-FL and apoE4-FL with various LA concentrations in the range of 3–3,000 *μ*M were measured (Fig. 5A and Supplementary Fig. S25; see Supplementary Fig. S26 with the control spectrum of LA). Both apoE-FL isoforms contain seven Trp residues, making them highly suitable for this type of protein-ligand interaction analysis [93,94]. Collected Trp emission spectra show fluorescence emission maxima at approximately 349 nm for apoE3-FL and 348 nm for apoE4-FL in the absence of LA, consistent with the findings of Hubin *et al.* [95]. Titration with LA did not induce a significant spectral shift in the emission maximum of either apoE isoform. However, fluorescence intensity decreased in a concentration-dependent manner upon LA addition. Remarkable fluorescence decreases occur at 2,250 µM and 3,000 µM LA for apoE3-FL, and at ≥1,500 µM LA for apoE4-FL. These results support an interaction between LA and both apoE isoforms. Furthermore, the singular value decomposition (SVD) identified two significant components for each dataset. The SVD amplitudes were globally fitted to a single-step binding model (apoE-FL + LA ⇌ apoE-FL–LA complex). The resulting rate constants yielded apparent equilibrium dissociation constants (*K*_D,app_) of 2,729 ± 132 *μ*M for the apoE3-FL–LA complex and 2,028 ± 121 μM for the apoE4–LA complex, indicating a non-specific interaction, consistent with predictions from our MD simulations (Figs. 5A and Supplementary Table S8; compare with Figs. 2F–2G, 3E and Supplementary Figs. S13–S14).

**Figure 5.**
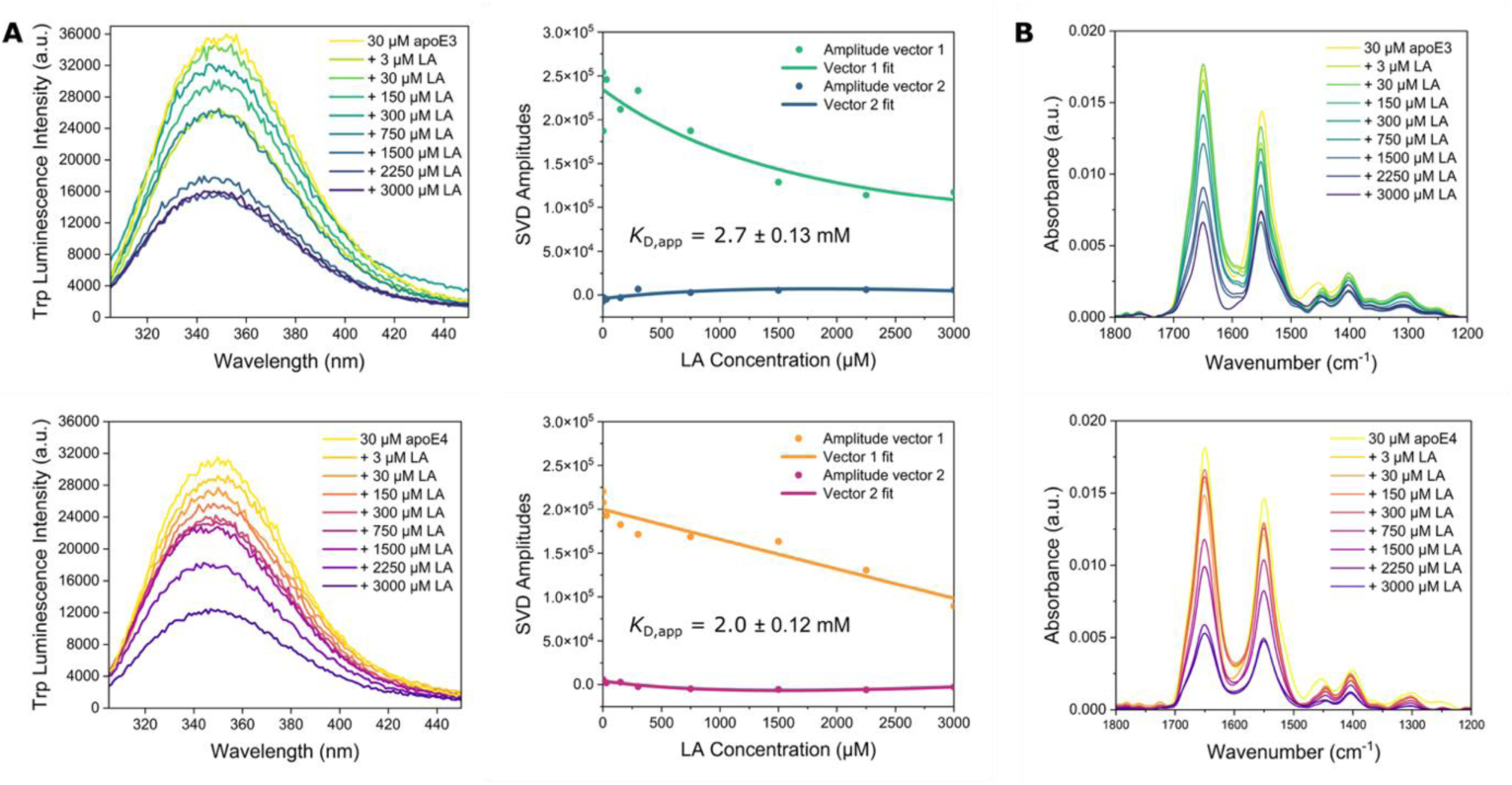
Experimental validation of the interaction between apoE-FL and LA using Trp emission measurement and ATR-FTIR. **A) Average Trp fluorescence emission spectra** of 30 *μ*M apoE3-FL (up) and apoE4-FL (down) with various LA concentrations in the range of 3–3,000 *μ*M, each averaged from a technical triplicate, and corresponding multivariate analysis by SVD (right) showing two identified components for each dataset with determined *K*_D,app_. The SVD-derived amplitudes (individual data points) were globally fitted (solid line) to a single-step binding model (apoE-FL + LA ⇌ apoE-FL–LA). All biological replicates are given in Supplementary Fig. S25. **B) ATR-FTIR absorbance spectra** of 30 *μ*M apoE3-FL (up) and apoE4-FL (down) with 3–3,000 *μ*M LA each, averaged from a technical duplicate. The spectra were cut to the region 1,800–1,200 cm^-1^, capturing the Amide I and Amide II peaks. There is no shift in the peak maxima, indicating no change in the secondary structure. All biological replicates are given in Supplementary Fig. S27.

#### Attenuated Total Reflectance coupled with Fourier Transform Infrared spectroscopy (ATR-FTIR)

Both apoE3-FL and apoE4-FL are dominantly *α*-helical proteins complemented with random coils [16,26]. To experimentally explore how the protein secondary structure of apoE-FL is influenced by LA, ATR-FTIR of 30 *μ*M apoE3-FL and apoE4-FL mixed with various LA concentrations in the range of 3–3,000 *μ*M was performed. Resulting ATR-FTIR absorbance spectra (Fig. 5B and Supplementary Fig. S27) show no significant shift of the Amide I and Amide II peaks, indicating that there is no major change in the secondary structure of apoE3-FL and apoE4-FL upon addition of LA. The Amide I peak maximum remains close to 1,650 cm^-1^ across all samples, which corresponds to a combination of α-helices and random coils present in both apoE isoforms [96]. The absence of major secondary structural alterations of apoE3-FL and apoE4-FL upon LA binding is consistent with our *in silico* simulations, which predicted only minor structural changes (Fig. 3G). Because ATR-FTIR spectroscopy provides a global, averaged representation of secondary structure rather than residue-specific, any subtle and localized changes such as those detailed by the *in silico* predictions (Supplementary Figs. S19–S22) cannot be captured by the technique.

#### Static and Dynamic Light Scattering (SLS and DLS)

Static Light Scattering (SLS) was used to monitor the effect of LA on the aggregation of apoE3-FL and apoE4-FL (Fig. 6A and Supplementary Figs. S28–S29). ApoE3-FL exhibited only a slow, modest increase in the SLS signal, consistent with its intrinsically low propensity for oligomerization and aggregation, as previously described in the literature [17]. In contrast, apoE4-FL exhibited a strong propensity for aggregation, with a rapid increase in light-scattering intensity during the first 2 h of the experiment, followed by a slower, continuous increase.

**Figure 6.**
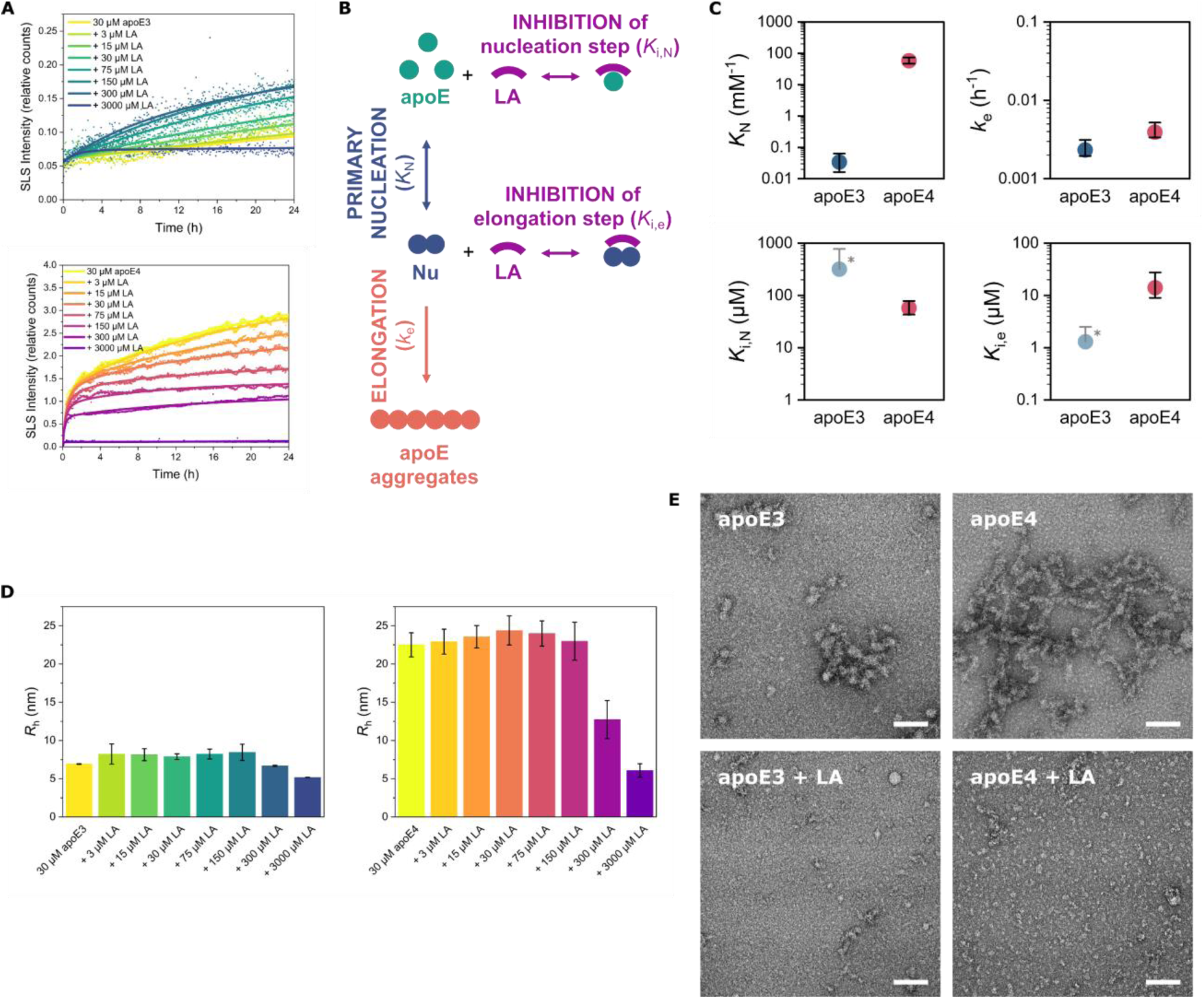
Experimental validation of the anti-aggregation effect of LA towards apoE3-FL and apoE4-FL. **A) SLS measurements of apoE3-FL and apoE4-FL with various LA concentrations** averaged from technical triplicates. The data were globally fitted in the KinTek Explorer software. LA negative control measurements are included in Supplementary Fig. S28. All biological replicates are given in Supplementary Fig. S29. **B) The model of apoE-FL aggregation described by two steps (nucleation and aggregate elongation), and its inhibition by LA**. The model was estimated based on the kinetic analysis of the SLS data (Nu = nucleus). C) Best-fit association constants for nucleus formation (*K*_N_), elongation rate constant (*k*_e_), inhibition constant of nucleus formation (*K*_i,N_), and inhibition constant of elongation (*K*_i,e_) for apoE3-FL and apoE4-FL in the presence of LA. These constants were derived from rate constants determined by the kinetic analysis of the SLS data. Error bars indicate asymmetric 95% confidence lower and upper limits determined by rigorous χ^2^ error surface analysis (FitSpace). (*) Lower limits for the inhibition constants (*K*_i,N_ and *K*_i,e_) of LA towards apoE3 could not be reliably estimated due to a low level of apoE3 aggregation. All values of individual kinetic parameters are given in Supplementary Table S9. D) Comparison of the *R*_h_ estimated from DLS measurements of apoE3-FL (left) and apoE4-FL (right) mixed with various LA concentrations averaged from three independent biological replicates, each consisting of a technical triplicate. Error bars indicate S.D. (*n* = 3). **E) Representative TEM images of apoE3-FL or apoE4-FL in the absence and presence of LA, demonstrating its anti-aggregation effect towards apoE3 and apoE4.** Samples of 30 µM apoE3-FL or apoE4-FL were incubated without or with 3,000 µM LA for 24 h at 37 °C, then diluted 2-fold prior to loading onto the grids. The micrographs are representative of 9 non-overlapping fields of view evaluated per experimental group. The scale bar is 100 nm.

SLS combined with numerical kinetic modeling identified a two-step apoE-FL aggregation mechanism consisting of primary nucleation and aggregate elongation (Figs. 6B and Supplementary Fig. S30). Kinetic analysis revealed that the key difference between apoE3-FL and apoE4-FL resides in the nucleation step: the apparent association constant for nucleus formation (*K*_N_) is approximately three orders of magnitude higher for apoE4-FL (58 mM^-1^) than for apoE3-FL (0.034 mM^-1^), while the elongation rate constants (*k*_e_) remain comparable for the two isoforms (0.0023 h^-1^ for apoE3-FL vs. 0.0040 h^-1^ for apoE4-FL). These results suggest that the enhanced aggregation of apoE4-FL is primarily driven by accelerated nucleation rather than aggregate growth (Fig. 6C).

Negative control samples containing 3–3,000 μM LA without apoE-FL showed concentration-dependent scattering intensity (Supplementary Fig. S28). The light scattering in the 3,000 μM LA sample exceeded even the aggregation-prone apoE4-FL control. This intrinsic scattering of LA can be explained by well-known LA self-assembling into micelle-like particles above its critical micelle concentration of 130 μM [97]. In contrast, adding apoE3-FL or apoE4-FL decreased light scattering across all LA concentrations compared to apoE-FL-free controls (Fig. 6A and Supplementary Fig. S29). This suggests that both apoE3-FL and apoE4-FL bind to LA and sequester the LA formations.

Concentration-dependent changes in the SLS profiles of apoE3-FL–LA mixtures indicate that LA binds to apoE3-FL and modulates its aggregation behavior. At lower LA concentrations, the modest increase in SLS signal is likely attributable to stabilization of soluble oligomeric intermediates, thereby contributing to the scattering signal. At the highest concentration tested (3,000 *μ*M LA), aggregation of apoE3-FL was essentially abolished. LA exerted a pronounced, concentration-dependent inhibitory effect on apoE4-FL aggregation even at sub-stoichiometric levels (15 *μ*M LA, corresponding to a 2:1 apoE4-FL:LA molar ratio). At 3,000 *μ*M LA, oligomerization and aggregate formation were completely inhibited, mirroring the inhibitory effect observed for apoE3-FL. Increasing LA concentrations progressively suppressed both primary nucleation and aggregate elongation, as quantified by the corresponding inhibition constants (*K*_i,N_ and *K*_i,e_; Fig. 6C and Supplementary Table S9). Although the impact of LA on apoE3-FL aggregation was considerably less pronounced than observed for apoE4-FL, kinetic analysis indicates a similar mode of interaction with both isoforms. By binding to and stabilizing monomeric apoE-FL and its soluble oligomeric species, LA modulates the nucleation and elongation steps, ultimately shutting down the aggregation pathway.

In parallel with the SLS, Dynamic Light Scattering (DLS) measurements were performed on the same samples. DLS confirms that LA reduces the hydrodynamic radius (*R*_h_) of both apoE-FL isoforms, as predicted by MD (Fig. 3D). *R*_h_ of apoE3-FL decreased from 6.9 nm to 5.1 nm upon addition of 3,000 μM LA. For apoE4-FL, *R*_h_ decreases from 22.5 nm to 12.7 nm at 300 µM LA and to 6.1 nm at 3,000 µM LA, indicating formation of compact lipid-protein complexes (Fig. 6D). The higher initial *R*_h_ of apoE4-FL (22.5 nm) compared to apoE3-FL (6.9 nm) indicates the presence of higher-order oligomeric species previously reported in the literature [98], which seem to dissolve at higher LA concentrations. Combined with the ATR-FTIR analysis (Fig. 5B), we suggest that the decrease in *R*_h_ upon LA addition is not accompanied by a major change in secondary structure but instead results from changes at tertiary or quaternary structural levels.

#### Transmission Electron Microscopy (TEM)

The significant anti-aggregation effect of LA on apoE-FL was further validated by TEM. While control apoE3-FL forms short filaments and apoE4-FL forms longer filaments after a 24 h incubation at 37 °C, addition of 3,000 µM LA completely suppresses aggregate formation in both apoE isoforms (Fig. 6E; see the LA control sample in Supplementary Fig. S31).

## Discussion

AD is a neurodegenerative disorder characterized by a complex interplay of Aβ toxicity, tau pathology, lipid dysregulation, neuroinflammation, and oxidative stress, mechanisms that are intrinsically linked to apoE. ApoE4 is the strongest genetic risk factor for late-onset AD and is functionally distinct from the neuroprotective apoE2 and the risk-neutral apoE3 isoforms. A major consequence of the apoE4 genotype is the impaired delivery of PUFAs and other fatty acids to neurons and an increased susceptibility to oxidative stress [30,33,34,99]. LA, a highly abundant essential omega-6 PUFA, sits at the crossroads of these pathways. Unesterified LA is highly prone to iron-catalyzed lipid peroxidation, yielding neurotoxic byproducts like 4-hydroxynonenal that trigger ferroptosis [99]. ApoE acts as a critical anti-ferroptotic factor by scaffolding and sequestering fatty acids [31,32]. This aligns with recent evidence demonstrating that apoE directly regulates neural free lipid dynamics and cellular lipid homeostasis, highlighting the physiological importance of characterizing fatty acid-apoE interactions at the molecular level [100]. While previous studies have extensively characterized mature lipidated apoE nanodiscs [22,24], the initial atomistic steps by which individual lipids and fatty acids, such as LA, interact with unlipidated apoE remain poorly understood. This study addresses this gap by employing an integrated approach combining theoretical MD simulations with biophysical experiments.

Virtual screening placed LA in the same small cavity of apoE4-NTD that has previously been exploited by known structure stabilizers [39]. The resulting SQM score (−35.1 kcal/mol) surpasses those of several proven reference binders (Supplementary Table S1), supporting LA as a plausible ligand for the target cavity and prompting our detailed investigation of its interactions with apoE. Based on our benchmarking, this docking score interpolates to a predicted *K*_D_ of ca. 120 µM. While the experimentally measured macroscopic affinity (*K*_D,app_ = 2.0–2.7 mM) is weaker than this prediction, the discrepancy is physically consistent with the properties of LA in aqueous solution. Specifically, its tendency to self-associate into micellar assemblies fundamentally shifts its macroscopic binding behavior away from the idealized 1:1 monomeric interaction assumed by the scoring function.

Although the simulations did not fully converge to an equilibrium due to the large scale of the sampled biophysical processes, our all-atom MD simulations proved highly insightful. They demonstrate that LA interacts with apoE via a concentration-dependent, multi-step mechanism. Initially, LA forms clusters that anchor to surface-exposed, positively charged residues, aligning with earlier atomistic simulations showing that basic residues drive initial phospholipid capture in apoE [28]. Subsequently, these fatty acid clusters spontaneously intercalate into the hydrophobic core of the NTD four-helix bundle. In the dimeric apoE-NTD_2_ models, this intercalation leads to a substantial widening of the inter-hairpin distances, distorting the native architecture and heavily skewing the H3 helix angle. As LA concentration increases, this structural distortion is massively exacerbated, forcing the critical W34 residue into a perpendicular orientation. In contrast, adaptive sampling MD simulations of monomeric apoE-FL reveal that while LA still penetrates the NTD, it simultaneously exerts a strong stabilizing effect on the highly dynamic CTD and the intrinsically disordered hinge region. The widespread distribution of LA binding sites across the protein surface effectively tethers the domains, leading to a more compact overall conformation, evidenced by a significantly reduced *R*_g_. While minor discrepancies in specific structural observables between the dimers and full-length models (such as the W34 χ1 orientation, *d1* widening, and H3 kinking) may partially reflect the distinct force fields required for their structural dynamics (AMBER ff14SB vs. CHARMM36m), the overarching remodeling of apoE remains unambiguous. Notably, the extensive disruption of the NTD occurred under ff14SB, which is a force field explicitly parameterized to stabilize native α-helical bundles. Observing such pronounced domain distortion within a conservative force field reinforces that LA-induced structural remodeling is a robust physical phenomenon rather than a computational artifact.

LA elicits distinct conformational responses from the two apoE variants in several aspects. In the NTD dimers, LA disrupts the apoE4-NTD_2_ bundle more severely than apoE3-NTD_2_, as evidenced by higher ranges of RMSD and *d1* values. More extensive disruption in apoE4 is accompanied by stronger, more localized electrostatic and van der Waals interactions with specific residues, including the mutational and heparin-binding sites. Moreover, LA contacts in apoE3-FL concentrated heavily within the CTD. In apoE4-FL, LA interactions were significantly more widespread across the NTD, hinge, and CTD. This aligns with recent literature demonstrating that apoE4 exhibits greater intrinsic conformational heterogeneity than apoE3 [26]. Backbone RMSF analysis also revealed that LA stabilization of the CTD and hinge is markedly stronger in apoE4-FL relative to its highly flexible ligand-free state than in apoE3-FL. Moreover, LA binding partially reverts the secondary structure of the apoE4-FL NTD to a state more closely resembling the ligand-free apoE3-FL, possibly thereby reducing the aggregation-prone structural deviations characteristic of the apoE4 variant. Additionally, our simulations suggest that apoE-FL aggregation is unlikely driven by β-strand formation, given their small ratio and location, which do not match previous hypotheses [92], but rather by the formation of non-amyloid-like filaments that retain native α-helical content [98].

The computational results were corroborated by our biophysical experimental findings, providing a multi-scale view of the LA-apoE interaction. NMR with apoE4-NTD confirmed that LA induces changes in the chemical environment of charged residues, tryptophan W34, and other hydrophobic residues, located in different regions of the protein, including residues buried in the NTD helix bundle (e.g., L159). This is consistent with multiple interaction sites between LA and apoE identified in our simulations. Tryptophan fluorescence spectroscopy determined apparent *K*_D,app_ values of 2.7 mM for apoE3-FL and 2.0 mM for apoE4-FL. This millimolar affinity physically confirms the MD prediction that LA engages apoE through widespread, non-specific surface interactions rather than anchoring to a single high-affinity pocket. ATR-FTIR spectroscopy indicated no global shifts in the helical or random coil secondary structure. This aligns with the MD data, which predicted only localized secondary structure reassignments (such as minor β-strand propensities near the hinge and coil-to-helix changes) while preserving the overall helical architecture. Furthermore, Chetty et al. [101] previously demonstrated localized helical instabilities in apoE4 via HDX-MS, providing a basis in the literature for the minor localized shifts observed in our simulations. Finally, DLS showed a marked decrease in *R*_h_ for both isoforms upon LA addition, with significant reductions achieved at a 1:10 apoE:LA ratio (*p*-value < 0.05, *t*-test, *n* = 3) and above (highest for a 1:100 ratio). However, the magnitude of this structural shift differed markedly between the variants. For apoE4-FL, this massive drop (from 22.5 to 6.1 nm) mainly reflects the dissolution or prevention of pre-existing higher-order oligomers, whereas the MD simulations predict the physical compaction of the monomer itself. Kinetic modeling of SLS data and TEM visualization highlighted potent anti-aggregation properties of LA. While apoE4-FL exhibits a primary nucleation constant (*K*_N_) approximately three orders of magnitude higher than apoE3-FL, high concentrations of LA (1:100 ratio) completely arrest both the nucleation and elongation phases. Our MDs showed that LA interferes with apoE-FL inter-domain interaction sites. This alteration physically destabilizes the structural interface required for apoE4 self-association, effectively shutting down the primary nucleation pathway.

Given the physicochemical similarities between LA and structurally complex lipids, our results provide a viable model for the early stages of apoE lipidation. Although large-scale separations of the NTD and CTD are known to drive lipoprotein assembly, which is a process heavily regulated by the intrinsically disordered hinge regions [90], the precise initiating atomistic events have not been previously described in detail. Our observation that LA spontaneously perforates the rigid NTD helical boundaries while concurrently binding and stabilizing the disordered hinge region provides an atomic-level picture of this global conformational reorganization. By disrupting the tight apoE4-NTD bundle and modulating inter-domain allostery, LA effectively primes the unlipidated apolipoprotein for its large-scale transition into the “open” double-belt antiparallel structure characteristic of mature nanodiscs [24,26,28].

Overall, our findings suggest that apoE functions as a dynamic scavenger for essential PUFAs, mediating global brain lipid homeostasis. Atomistic simulations have previously demonstrated that phospholipids can associate with apoE and alter its conformational dynamics [28]. Expanding on these insights, our work shows that LA engages unlipidated apoE via a concentration-dependent, multi-step mechanism with millimolar macroscopic affinity: (i) fatty acid clusters anchor to basic surface residues, (ii) spontaneously intercalate into the N-terminal four-helix bundle, and (iii) compact the full-length protein (Fig. 7). In the context of AD, the pronounced structural disruption and intrinsically higher primary nucleation constant of the apoE4 isoform may compromise its capacity to efficiently sequester these fatty acids. Because free LA is highly vulnerable to iron-catalyzed peroxidation, an unstable apoE4–LA interface could leave neural membranes exposed to oxidative stress and downstream ferroptotic cascades. Importantly, the fatty acid binding surface overlaps the self-association interface of apoE4, meaning that lipid loading simultaneously blocks pathological assembly. The isoform difference is therefore kinetic rather than thermodynamic: apparent LA affinities differ by less than 1.4-fold between apoE3-FL and apoE4-FL, and simulated interaction energies are statistically indistinguishable, whereas the primary nucleation constant (*K*_N_) is roughly three orders of magnitude higher for apoE4-FL. Thus, the apoE4 liability lies in how rapidly this interface self-associates once vacated, rather than in how tightly it binds fatty acid. This points to a therapeutic logic that remains to be tested: molecules binding at this interface, as LA does here, should suppress apoE4 self-assembly in a manner relevant to late-onset AD. Whether they can do so while preserving apoE’s fatty-acid scavenging function, rather than competing with it, is an open question that follows directly from the overlap we describe.

**Figure 7.**
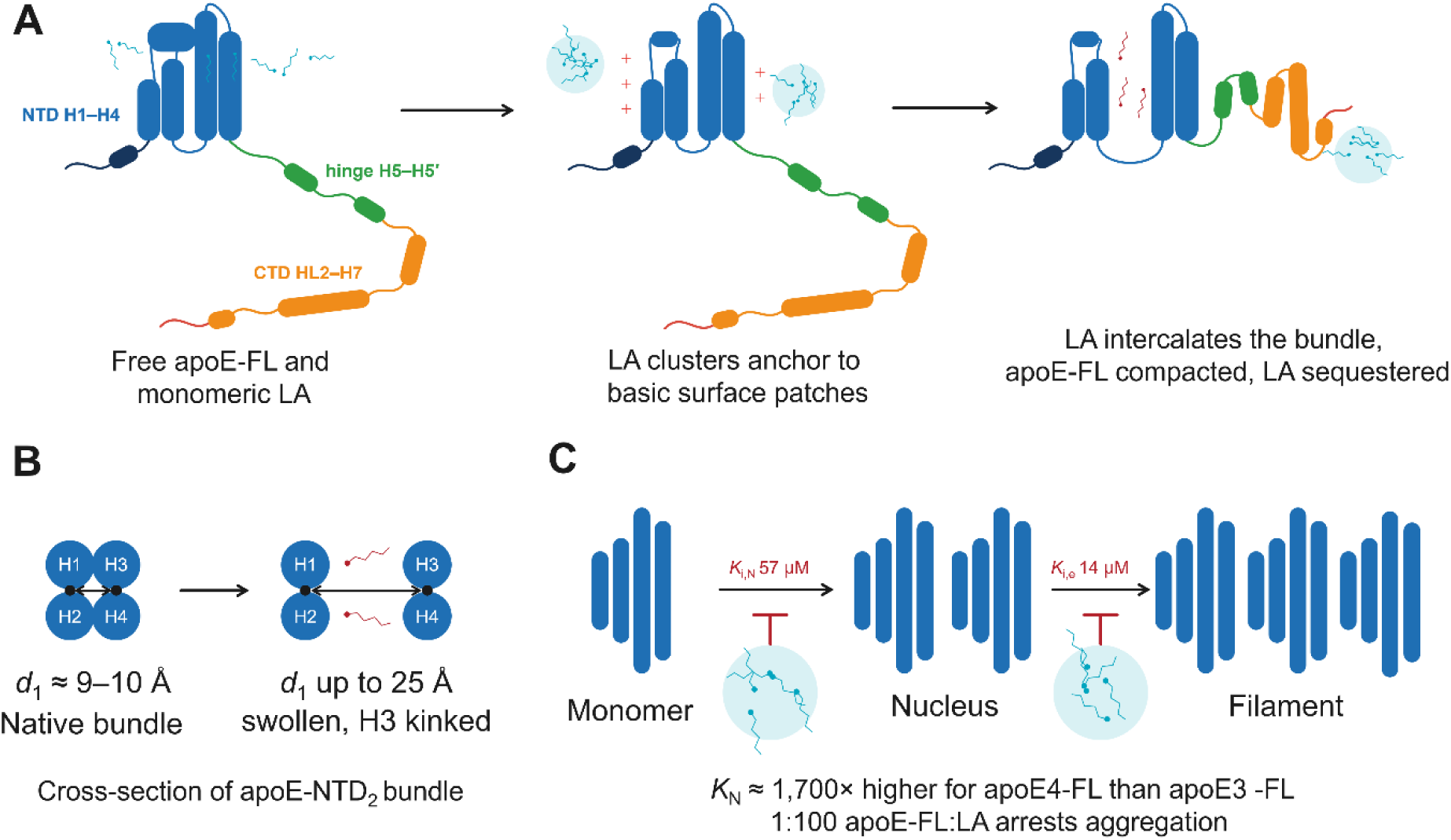
Unlipidated apoE as a high-capacity scavenging scaffold for free fatty acids: LA remodels apoE-FL and blocks the self-association that drives apoE4-FL aggregation. **A) Binding mechanism.** LA first forms clusters, which anchor electrostatically to the arginine- and lysine-rich surface of the NTD: the heparin-binding site (residues ∼136–150), and the region around the apoE4-defining residue 112. LA then perforates the four-helix bundle, while further clusters tether the hinge and CTD against it, compacting the protein and sequestering the fatty acid. For apoE4-FL the hydrodynamic radius falls from 22.5 to 6.1 nm at a 1:100 apoE-FL:LA ratio due to dissolution of pre-existing higher-order oligomers. **B) Changes in apoE bundle anatomy.** Intercalated LA widens the inter-hairpin distance *d*_1_ of apoE-NTD₂ from ∼9–10 Å in the crystal structures to as much as 25 Å and skews the H3 angle α from 175° to 120°. **C) Impacts on aggregation.** ApoE4-FL has a nucleus-formation constant *K*_N_ ∼1,700-fold above apoE3-FL, while elongation rate constants are comparable. LA inhibits both steps (*K*_i,N_ = 57 µM, *K*_i,e_ = 14 µM for apoE4) and arrests aggregation at 1:100 apoE-FL:LA. Fatty acid binding surface overlaps the self-association interface; lipid loading and suppression of pathological assembly are two faces of the same event. Notice: this schematic projection depicts *in vitro* behavior of purified, non-lipidated protein; no cellular, peroxidation or ferroptosis endpoint was measured.

Several limitations of this study should be noted. All experiments were performed in vitro using purified, non-lipidated protein, without cellular, neuronal, or in vivo validation or direct measurements of lipid peroxidation, ferroptosis, or neurotoxicity. Moreover, the macroscopic affinity of LA for apoE (*K*_D,app_ = 2.0–2.7 mM) exceeds expected concentrations of free, unesterified LA in the brain, indicating that the observed remodeling relies on multivalent avidity from clustered fatty acid binding rather than a single high-affinity site. Consistent with this mechanism, apoE4-FL aggregation was already suppressed at 15 µM LA (a sub-stoichiometric 2:1 apoE:LA ratio well below the 130 µM critical micelle concentration), confirming that the anti-aggregation activity is not an artifact of micellar LA. Establishing whether LA or related PUFAs modulate apoE4 aggregation in cellular and in vivo models, and whether this confers protection against ferroptotic damage, remains an essential next step. As a follow-up, we are currently investigating interactions between fatty acids and small molecules and lipidated apoE-FL, both computationally and experimentally.

## Conclusions

In conclusion, our integrated computational and biophysical study shows that linoleic acid (LA) engages unlipidated apoE via surface electrostatic anchoring and N-terminal four-helix bundle intercalation, remodeling the protein into a compact conformation. Because the fatty-acid binding surface overlaps the self-association interface, LA neutralizes apoE4’s high aggregation propensity while establishing unlipidated apoE as a scavenging scaffold that shields polyunsaturated fatty acids from peroxidation and initiates lipoprotein biogenesis. These insights provide a structural framework for designing therapeutics that stabilize non-aggregating apoE4 conformations in Alzheimer’s disease, while our ongoing computational and experimental studies extend this investigation to lipidated apoE-FL.

## Acknowledgements

Computational resources were provided by e-INFRA CZ (No. LM2018140) and ELIXIR-CZ (No. LM2023055 MEYS). The authors also acknowledge the Josef Dadok National NMR Centre of CEITEC Masaryk University for NMR measurements.

## Authors’ contributions

SMM performed the molecular dynamics simulations, analyzed and interpreted the data, and wrote the manuscript. JC and AL conducted biophysical measurements, analyzed and interpreted the data, and wrote the manuscript. AK and KR conducted biophysical measurements and analyzed and interpreted the data. SME performed virtual screening, analyzed and interpreted the data, and wrote the manuscript. JPI calculated secondary structures and analyzed and interpreted the data. MS conducted biophysical measurements. ZP conceived and coordinated the study and analyzed and interpreted the data. JD, MM, and DB conceived and coordinated the study and interpreted the data. SM conceived the study and interpreted the data. All authors reviewed and edited the manuscript.

## Availability of data and materials

The computational and biophysical experimental datasets generated and analyzed in this study are deposited in the Zenodo repository under DOI: <u>10.5281/zenodo.24562791</u> (Ref. [102]). The archive contains molecular dynamics input files, force-field parameters, processed trajectories, analysis scripts, and raw and processed biophysical datasets supporting all main and supplementary figures.

## Declarations

### Ethics approval and consent to participate

Not applicable.

### Consent for publication

All authors have approved the content of this manuscript and provided consent for publication.

## Abbreviations

AD: Alzheimer’s disease;
apoE: apolipoprotein E;
apoE-FL: monomeric full-length apoE;
apoE-NTD_2_: dimeric N-terminal domain apoE;
ATR-FTIR: Attenuated Total Reflectance coupled with Fourier Transform Infrared spectroscopy;
Aβ: amyloid-beta;
CSP: chemical shift perturbation;
CTD: C-terminal domain;
DLS: Dynamic Light Scattering;
HMQC: Heteronuclear Multiple Quantum Coherence;
LA: linoleic acid;
LIE: Linear Interaction Energy;
MD: molecular dynamics;
MM/GBSA: Molecular Mechanics/Generalized Born Surface Area;
NMR: Nuclear Magnetic Resonance;
NTD: N-terminal domain;
PUFA: polyunsaturated fatty acid;
*R*_g_: radius of gyration;
*R*_h_: hydrodynamic radius;
SLS: Static Light Scattering;
SQM: semi-empirical quantum mechanics;
TEM: Transmission Electron Microscopy.

