## Supplementary tables and figures for "Linoleic acid remodels apolipoprotein E towards a compact, non-aggregating state"

*Corresponding authors: Martin Marek (martin.marek@recetox.muni.cz), Zbynek Prokop (zbynek@chemi.muni.cz), David Bednar (davidbednar1208@gmail.com).


#### SUPPLEMENTARY INFORMATION

#### Contents


Supplementary Tables ... 2

Supplementary Figures ... 9

References ... 33

### Supplementary Tables

**Supplementary Table S1. Reference calculation used to define the SQM score limit.** The table lists the dissociation constants ($K_{\mathrm{D}}$) of the eight compounds with NMR-measured apoE4-NTD affinities reported by Petros et al. [1], and their SQM scores calculated using the docking protocol described in the Methods. Scores were calculated for the monomeric apoE4-NTD and dimeric apoE4-$NTD_2$ generated from crystal mates of PDB ID 6NCO. Compound numbering follows Petros et al. [1], with compound 3 being the co-crystallized ligand in that structure. The weakest binder (compound 1) scored −30.6 kcal/mol on the monomer, and this was considered our score limit. The last row gives the Pearson correlation coefficient ($R$) between $\log_{10}(K_D/\mu M)$ and the SQM score ($n = 8$, $p$-value = 0.016 for the monomer and $p$-value = 0.087 for the dimer).

| Compound | NMR $K_{\mathrm{D}}$ (μM) | SQM score, apoE4-NTD (kcal/mol) | SQM score, apoE4-$NTD_2$ (kcal/mol) |
| --- | --- | --- | --- |
| **1** | 900 | −30.6 | −33.8 |
| **2** | 230 | −34.1 | −37.5 |
| **3** | 30 | −43.8 | −48.9 |
| **4** | 20 | −43.5 | −45.7 |
| **5** | 20 | −42.7 | −44.5 |
| **6** | 8 | −45.3 | −47.2 |
| **7** | 5 | −40.2 | −44.2 |
| **8** | 5 | −40.0 | −38.6 |
| **Pearson $R$** | | 0.80 | 0.64 |

**Supplementary Table S2. NMR acquisition and processing parameters.**

| Pulse program | SF-HMQC-F3-GP-PH (structure) | HN-CA-GP-WG-3D | CB-CA-CO-NH-GP-WG-3D | NOESY-HMQC-F3-GP-PH-3D | HN-CA-CO-GP-WG-3D | HN-CO-GP-WG-3D | SF-HMQC-F3-GP-PH (titration) |
|---|---|---|---|---|---|---|---|
| **Spectrometer (MHz)** | 950 | 950 | 950 | 950 | 600 | 600 | 600 |
| **Protein concentration (µM)** | 158 | 158 | 158 | 158 | 300 | 300 | 90 |
| **D1 (s)** | 0.3 | 1 | 1 | 1 | 1 | 1 | 0.3 |
| **Scans** | 16 | 8 | 16 | 24 | 24 | 16 | 16 |
| **Acquisition (s)** | 0.066 | 0.078 | 0.078 | 0.078 | 0.125 | 0.125 | 0.106 |
| **P90° ($^1H$) (µs)** | 9.35 | 9.35 | 9.35 | 9.26 | 8.94 | 8.94 | 8.94 |
| **P90° ($^1H$) (W)** | 14 | 14 | 14 | 18.753 | 6.8475 | 6.8475 | 6.8475 |
| **TD (F1)** | 128 | 128 | 128 | 128 | 128 | 128 | 128 |
| **TD (F2)** | 2048 | 40 | 40 | 40 | 40 | 40 | 2048 |
| **TD (F3)** | | 2048 | 2048 | 2048 | 2048 | 2048 | |
| **SI (F1)** | 1024 | 256 | 256 | 256 | 256 | 256 | 1024 |
| **SI (F2)** | 2048 | 128 | 128 | 128 | 128 | 128 | 2048 |
| **SI (F3)** | | 2048 | 2048 | 2048 | 2048 | 2048 | |
| **SSB shift*** | 3 | 2 | 2 | 2 | 2 | 2 | 3 |

*SSB is the shifted sine bell.

**Supplementary Table S3. $^{15}N$ and $^{1}H$ chemical shifts (CS) and chemical shift perturbations (CSP)** for single-point CSP of apoe4-NTD alone and in the presence of 1 molar equivalent of LA (apoE4-NTD + 1 LA). CSP values above $2\sigma$ are considered highly significant (CSP standard deviation $\sigma = 0.0187$).

| Position | Residue | ApoE4-NTD | | ApoE4-NTD + 1 LA | | CSP (ppm) |
|---|---|---|---|---|---|---|
| | | $^{15}N$ CS (ppm) | $^{1}H$ CS (ppm) | $^{15}N$ CS (ppm) | $^{1}H$ CS (ppm) | |
| 21 | Q | 124.52 | 8.51 | 124.52 | 8.49 | 0.0157 |
| 22 | S | 116.11 | 8.51 | 116.18 | 8.51 | 0.0268 |
| 23 | G | 110.54 | 8.09 | 110.44 | 8.09 | 0.0402 |
| 29 | A | 123.08 | 7.68 | 123.08 | 7.68 | 0.0078 |
| 31 | G | 107.22 | 8.51 | 107.22 | 8.50 | 0.0157 |
| 33 | F | 122.13 | 8.18 | 122.13 | 8.17 | 0.0157 |
| 34 | W | 120.33 | 9.55 | 120.35 | 9.51 | 0.0413 |
| 35 | D | 120.69 | 9.05 | 120.48 | 9.03 | 0.0865 |
| 39 | W | 121.10 | 7.52 | 121.03 | 7.51 | 0.0279 |
| 64 | M | 124.45 | 8.95 | 124.45 | 8.93 | 0.0235 |
| 71 | L | 124.73 | 8.71 | 124.66 | 8.69 | 0.0311 |
| 103 | R | 119.59 | 7.95 | 119.70 | 7.93 | 0.0431 |
| 104 | L | 118.96 | 7.44 | 118.98 | 7.44 | 0.0094 |
| 105 | G | 104.45 | 8.34 | 104.49 | 8.33 | 0.0155 |
| 113 | G | 106.13 | 9.37 | 106.10 | 9.36 | 0.0206 |
| 120 | G | 104.49 | 7.73 | 104.49 | 7.72 | 0.0078 |
| 127 | G | 108.84 | 8.60 | 108.83 | 8.58 | 0.0200 |
| 138 | A | 120.85 | 8.56 | 120.83 | 8.54 | 0.0197 |
| 139 | S | 112.55 | 7.88 | 112.62 | 7.90 | 0.0401 |
| 140 | H | 122.61 | 8.28 | 122.40 | 8.26 | 0.0820 |
| 141 | L | 118.27 | 9.21 | 118.23 | 9.19 | 0.0271 |
| 150 | R | 119.36 | 7.72 | 119.36 | 7.71 | 0.0157 |
| 151 | D | 120.30 | 8.81 | 120.42 | 8.79 | 0.0500 |
| 152 | A | 125.99 | 9.17 | 125.92 | 9.15 | 0.0311 |
| 157 | K | 122.37 | 7.96 | 122.44 | 7.94 | 0.0311 |
| 158 | R | 118.71 | 8.22 | 118.68 | 8.21 | 0.0206 |
| 159 | L | 120.70 | 8.72 | 120.56 | 8.71 | 0.0571 |
| 160 | A | 121.55 | 8.02 | 121.48 | 8.00 | 0.0311 |
| 161 | V | 116.90 | 7.61 | 116.90 | 7.59 | 0.0157 |
| 162 | Y | 121.00 | 7.71 | 121.03 | 7.70 | 0.0155 |
| 163 | Q | 117.03 | 8.27 | 117.03 | 8.25 | 0.0235 |
| 164 | A | 121.65 | 7.93 | 121.67 | 7.92 | 0.0130 |
| 165 | G | 106.51 | 8.11 | 106.54 | 8.08 | 0.0270 |

**Supplementary Table S4. Total interaction energies between LA and apoE-$NTD_2$ during MD simulations in the presence of 10 and 85 LA molecules.** Average MM/GBSA ($\Delta E_{bind}$) and LIE ($\Delta E_{elec}$ and $\Delta E_{vdW}$) values and respective standard deviations (S.D.) are presented.

| **Average energy ± S.D.** | **MM/GBSA[a] (kcal/mol)** | **LIE[b] (kcal/mol)** | |
| --- | --- | --- | --- |
| | $\Delta E_{bind}$ | $\Delta E_{elec}$ | $\Delta E_{vdw}$ |
| **ApoE3-$NTD_2$ + 10 LA** | -205.3 ± 47.4 | -605.5 ± 200.4 | -185.8 ± 44.1 |
| **ApoE4-$NTD_2$ + 10 LA** | -269.6 ± 75.9 | -836.2 ± 223.0 | -225.8 ± 64.1 |
| **ApoE3-$NTD_2$ + 85 LA** | -540.6 ± 141.0 | -1539.0 ± 500.3 | -572.6 ± 123.0 |
| **ApoE4-$NTD_2$ + 85 LA** | -597.8 ± 141.9 | -2009.6 ± 687.3 | -594.3 ± 151.0 |

[a]$N$ = 8,000 frames were analyzed; [b]$N$ = 80,000 frames were analyzed; $\Delta E_{elec}$ corresponds to the electrostatic component and $\Delta E_{vdW}$ to the van der Waals energy.

**Supplementary Table S5. The ten residues with the strongest average MM/GBSA interaction energies ($\Delta E_{bind}$) between LA and apoE-$NTD_2$ during MD simulations in the presence of 10 and 85 LA molecules.** Average values and S.D. are presented.

| **ApoE3-$NTD_2$ + 10 LA** | | | | **ApoE4-$NTD_2$ + 10 LA** | | | |
| --- | --- | --- | --- | --- | --- | --- | --- |
| **Residue** | **#** | $\Delta E_{bind}$ | **S.D.** | **Residue** | **#** | $\Delta E_{bind}$ | **S.D.** |
| ARG | 145B | -9.2 | 8.5 | ARG | 145B | -16.1 | 10.9 |
| TRP | 34B | -5.4 | 5.1 | ARG | 142B | -10.0 | 8.0 |
| ARG | 142A | -4.8 | 5.7 | LYS | 146B | -6.7 | 6.1 |
| ARG | 38B | -4.7 | 5.3 | ARG | 61A | -6.5 | 7.0 |
| ARG | 114A | -4.0 | 5.3 | TRP | 34B | -6.0 | 5.1 |
| LEU | 149B | -3.9 | 3.3 | ARG | 119A | -5.5 | 6.3 |
| LYS | 75A | -3.9 | 5.4 | ARG | 38B | -5.1 | 5.7 |
| ARG | 142B | -3.8 | 5.4 | ARG | 112A | -4.5 | 5.8 |
| LYS | 143A | -3.7 | 4.7 | LEU | 149B | -4.5 | 3.5 |
| ARG | 92A | -3.5 | 4.7 | ARG | 114A | -4.5 | 5.7 |
| **ApoE3-$NTD_2$ + 85 LA** | | | | **ApoE4-$NTD_2$ + 85 LA** | | | |
| **Residue** | **#** | $\Delta E_{bind}$ | **S.D.** | **Residue** | **#** | $\Delta E_{bind}$ | **S.D.** |
| ARG | 142B | -20.0 | 12.0 | ARG | 145B | -26.1 | 16.3 |
| ARG | 145B | -17.9 | 11.5 | ARG | 142B | -24.9 | 13.9 |
| ARG | 142A | -12.8 | 10.1 | LYS | 72A | -19.4 | 11.7 |
| LYS | 75B | -12.1 | 10.3 | LYS | 146B | -18.1 | 13.0 |
| ARG | 92A | -12.0 | 8.9 | LYS | 143B | -16.5 | 11.4 |
| ARG | 92B | -10.9 | 8.7 | ARG | 112A | -16.1 | 9.5 |
| ARG | 147A | -10.2 | 7.3 | ARG | 119A | -15.0 | 10.4 |
| ARG | 134A | -10.0 | 8.5 | ARG | 61A | -13.6 | 8.9 |
| ARG | 119A | -9.8 | 8.8 | LYS | 75A | -11.8 | 8.9 |
| ARG | 114A | -9.4 | 7.2 | ARG | 38B | -11.3 | 7.9 |

**Supplementary Table S6. Total MM/GBSA and LIE interaction energies between LA and apoE-FL during MD simulations in the presence of 85 LA molecules.** Average MM/GBSA ($\Delta E_{\text{bind}}$) and LIE ($\Delta E_{\text{elec}}$ and $\Delta E_{\text{vdW}}$) values and S.D. are presented.

| Total average energy ± S.D. | MM/GBSA[a] (kcal/mol) | LIE[b] (kcal/mol) | |
|---|---|---|---|
| | $\Delta E_{\text{bind}}$ | $\Delta E_{\text{elec}}$ | $\Delta E_{\text{vdw}}$ |
| **ApoE3-FL + 85 LA** | -496.3 ± 75.4 | -2128.4 ± 439.0 | -369.4 ± 60.5 |
| **ApoE4-FL + 85 LA** | -532.8 ± 79.0 | -2158.7 ± 496.5 | -405.5 ± 64.0 |

[a]$N$ = 20,000 frames were analyzed; [b]$N$ = 200,000 frames were analyzed; $\Delta E_{\text{elec}}$ corresponds to the electrostatic component and $\Delta E_{\text{vdW}}$ to the van der Waals energy.

**Supplementary Table S7. The ten residues with the strongest average MM/GBSA interaction energies ($\Delta E_{\text{bind}}$) between LA and apoE-FL during MD simulations in the presence of 85 LA molecules.** Average values and S.D. are presented.

| ApoE3-FL + 85 LA | | | | ApoE4-FL + 85 LA | | | |
|---|---|---|---|---|---|---|---|
| **Residue** | **#** | **Avg. $\Delta E_{\text{bind}}$** | **S.D.** | **Residue** | **#** | **Avg. $\Delta E_{\text{bind}}$** | **S.D.** |
| ARG | 228 | -19.6 | 12.1 | LYS | 72 | -23.0 | 14.4 |
| ARG | 226 | -19.2 | 11.8 | ARG | 32 | -19.0 | 11.4 |
| ARG | 224 | -19.1 | 11.9 | ARG | 189 | -18.9 | 11.3 |
| LYS | 233 | -19.0 | 12.4 | ARG | 191 | -18.7 | 11.7 |
| ARG | 240 | -17.3 | 10.8 | ARG | 178 | -17.0 | 10.9 |
| ARG | 251 | -16.2 | 10.6 | LYS | 69 | -16.8 | 9.8 |
| ARG | 191 | -16.2 | 10.8 | LYS | 75 | -16.2 | 12.8 |
| ARG | 189 | -15.5 | 11.3 | ARG | 180 | -16.2 | 10.7 |
| ARG | 215 | -12.9 | 9.5 | ARG | 224 | -15.8 | 10.1 |
| ARG | 32 | -12.7 | 8.2 | ARG | 215 | -15.1 | 10.4 |

**Supplementary Table S8. Apparent dissociation equilibrium constants of apoE3-FL or apoE4-FL with LA.** The $K_{\text{D,app}}$ constants, standard errors (S.E.), lower and upper limits were determined by SVD analysis of the presented Trp emission spectra (Supplementary Fig. S25), numerical global fitting and by confidence contour analysis for $\chi^2$ threshold of 0.95, and are all in μM units.

| Sample | $K_{D,app}$ (μM) | S.E. | Lower limit | Upper limit |
|---|---|---|---|---|
| **ApoE3** | 2,729 | 132 | 1260 | 4,050 |

| | | | | |
|---|---|---|---|---|
| **ApoE4** | 2,028 | 121 | 631 | 4,460 |

**Supplementary Table S9. Values, S.E, and confidence intervals of kinetic parameters describing the aggregation of apoE3-FL (up) or apoE4-FL (down) and its inhibition by LA.** The parameters were determined from the global numerical fit of experimental data measured by SLS. The statistics resulted from confidence contour analysis for a $\chi^2$ threshold of 0.95.

| **ApoE3 + LA** | | | |
|---|---|---|---|
| **Parameter** | **Value** | **Lower limit** | **Upper limit** |
| $k_{+1}$ $[mM^{-1} \cdot h^{-1}]$ | 0.13 | 0.09 | 0.18 |
| $k_{-1}$ $[h^{-1}]$ | 0.04 | 0.0004 | 0.07 |
| $k_{+2}$ $[mM^{-1} \cdot h^{-1}]$ | 0.10 | 0.06 | 0.15 |
| $k_{-2}$ $[h^{-1}]$ | 3.0 | 2.4 | 3.7 |
| $k_{+3} = k_e$ $[h^{-1}]$ | 0.0023 | 0.0020 | 0.0031 |
| $k_{+4}$ $[mM^{-1} \cdot h^{-1}]$ | 23 | 15 | 36 |
| $k_{-4}$ $[h^{-1}]$ | 0.030 | 0.0003 | 0.038 |
| $K_N$ $[mM^{-1}]$ | 0.034 | 0.016 | 0.064 |
| $K_{i,N}$ $[\mu M]$ | 318 | n.a. | 778 |
| $K_{i,e}$ $[\mu M]$ | 1.3 | n.a. | 2.5 |
| **ApoE4 + LA** | | | |
| **Parameter** | **Value** | **Lower limit** | **Upper limit** |
| $k_{+1}$ $[mM^{-1} \cdot h^{-1}]$ | 6 | 5 | 7 |
| $k_{-1}$ $[h^{-1}]$ | 0.32 | 0.29 | 0.38 |
| $k_{+2}$ $[mM^{-1} \cdot h^{-1}]$ | 28 | 25 | 31 |
| $k_{-2}$ $[h^{-1}]$ | 0.48 | 0.42 | 0.54 |
| $k_{+3} = k_e$ $[h^{-1}]$ | 0.004 | 0.003 | 0.005 |
| $k_{+4}$ $[mM^{-1} \cdot h^{-1}]$ | 16 | 13 | 21 |
| $k_{-4}$ $[h^{-1}]$ | 0.23 | 0.18 | 0.36 |
| $K_N$ $[mM^{-1}]$ | 58 | 47 | 74 |

| | | | |
|---|---|---|---|
| **$K_{i,N}$ [μM]** | 57 | 43 | 78 |
| **$K_{i,e}$ [μM]** | 14 | 9 | 27 |

### Supplementary Figures

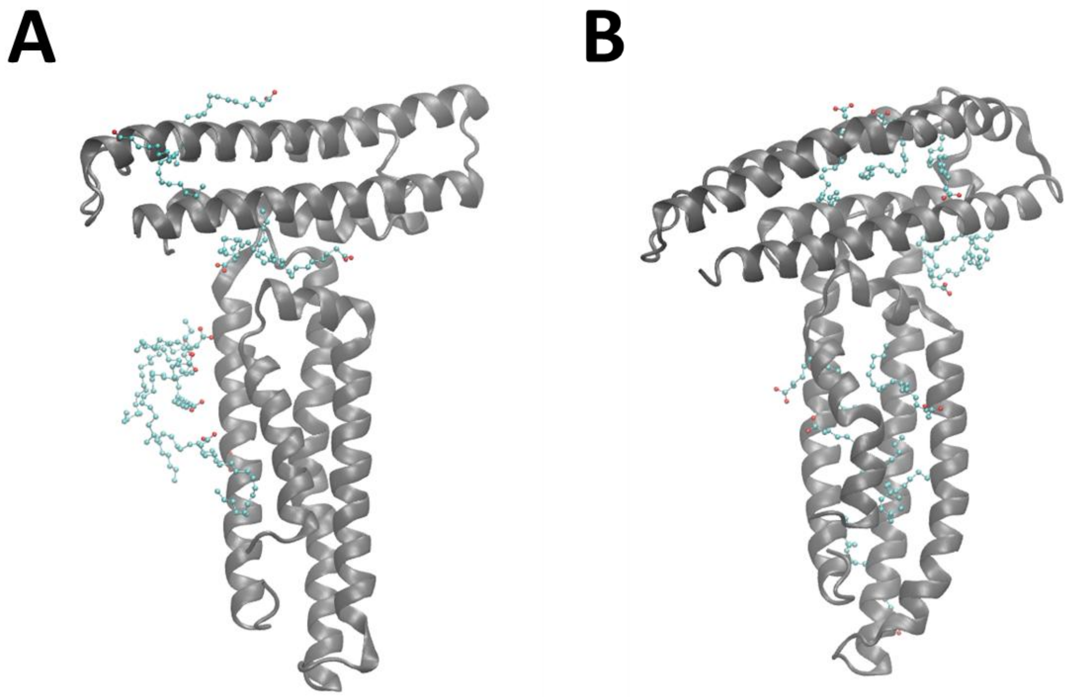


**Supplementary Figure S1. Binding of LA in MD simulations of apoE4-$NTD_2$ with 10 LA.** A) Early stages of an MD simulation (1.4 μs). B) Later stages of an MD simulation (2 μs) when LA penetrates the four-helix bundle of the NTD.

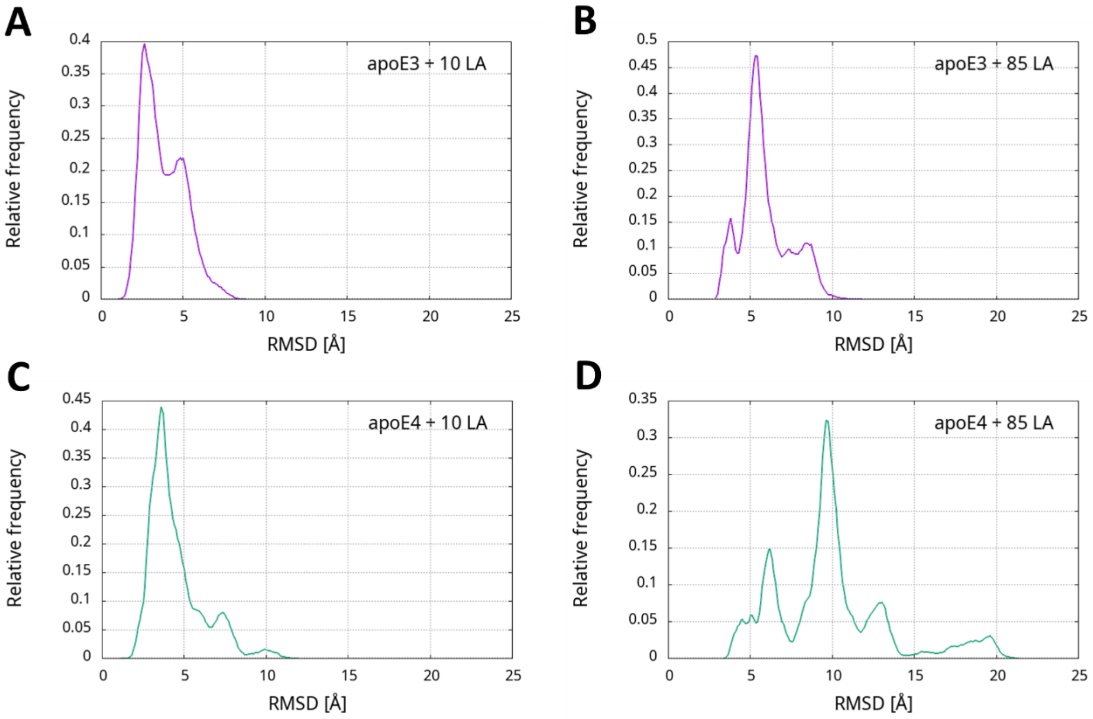


**Supplementary Figure S2. Distribution of the RMSD of protein $C_\alpha$ atoms in MD simulations of apoE-$NTD_2$ in the presence of 10 or 85 LA molecules.** A) apoE3-$NTD_2$ with 10 LA; B) apoE3-$NTD_2$ with 85 LA; C) apoE4-$NTD_2$ with 10 LA; D) apoE4-$NTD_2$ with 85 LA.

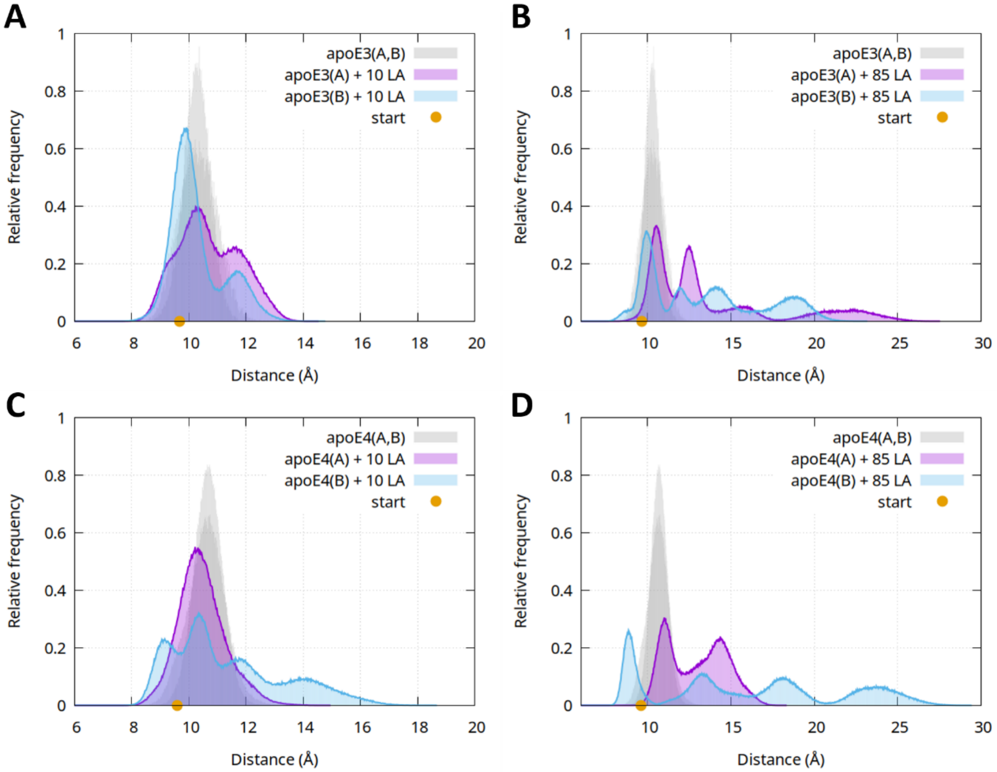


**Supplementary Figure S3. Distribution of the NTD inter-hairpin distance during MD simulations of apoE-$NTD_2$.** The distances between helical hairpins H1–H2 and H3–H4 are shown for apoE3-$NTD_2$ (A and B) and apoE4-$NTD_2$ (C and D) in the presence of 10 LA (A and C) and 85 LA molecules (B and D). Inter-hairpin distance *d1* (Fig. 2D in the main manuscript) is defined as the separation between the center of mass of Cα atoms of residues L30/T67 and that of L104/L149. Lines and shading represent the *d1* distributions in chains A and B (in purple and blue, respectively), in the presence of LA. Corresponding distributions in the absence of LA (apoE-$NTD_2$ only) [2] are shown as superimposed grey regions for both chains. Distance *d1* in the crystal structures is indicated by the orange circles on the x-axis.

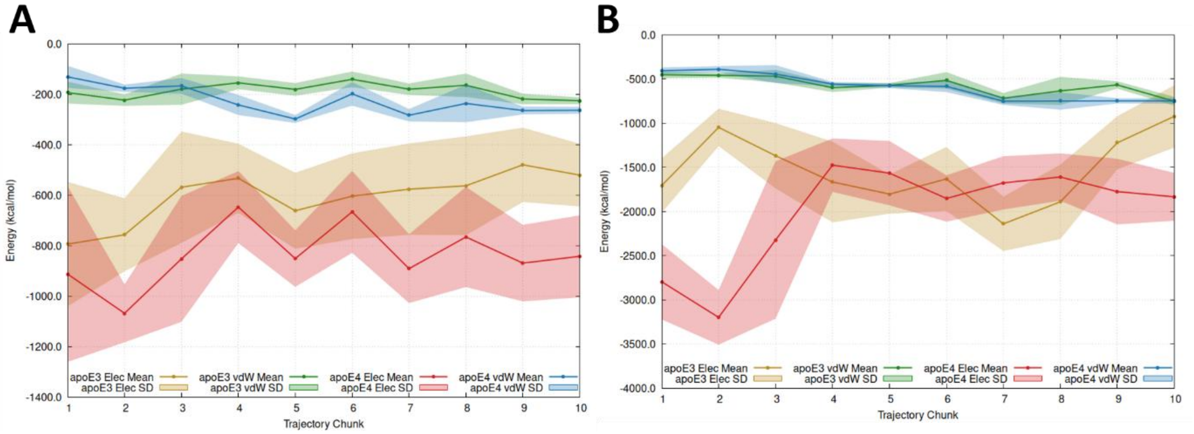


**Supplementary Figure S4. Total LIE interaction energies along the MDs computed for sequential MD chunks of the concatenated trajectories** (A) ApoE3-$NTD_2$ and apoE4-$NTD_2$ with 10 LA, or (B) apoE3-$NTD_2$ and apoE4-$NTD_2$ with 85 LA. The four independent replicas of each system were concatenated into a single trajectory, and this was split into ten equal chunks, for which the total LIE electrostatic (Elec) and van der Waals (vdW) components were calculated and the respective mean and S.D. values were extracted. While LA interacted more strongly with apoE4-$NTD_2$ than apoE3-$NTD_2$ in many chunks, this was not always the case.

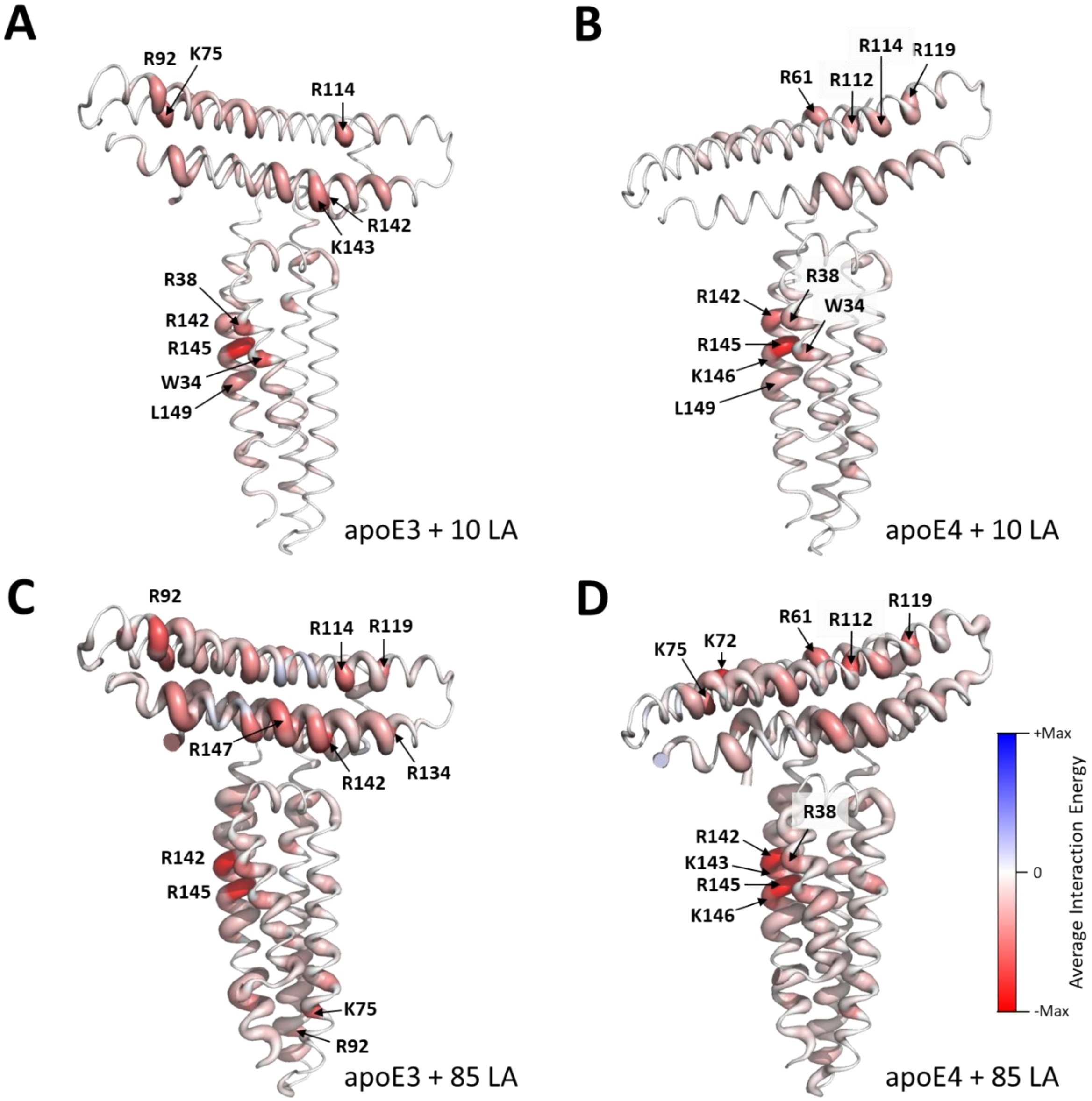


**Supplementary Figure S5. Average MM/GBSA interaction energies between LA and apoE-$NTD_2$ during MD simulations in the presence of 10 and 85 LA molecules mapped on the respective structures.** A) ApoE3-$NTD_2$ with 10 LA; B) apoE4-$NTD_2$ with 10 LA; C) apoE3-$NTD_2$ with 85 LA; D) apoE4-$NTD_2$ with 85 LA. The energy scale is symmetric and based on the maximum absolute interaction, colored red for negative (favorable) energies and blue for positive (unfavorable) energies. The ten residues with the strongest interactions are labeled.

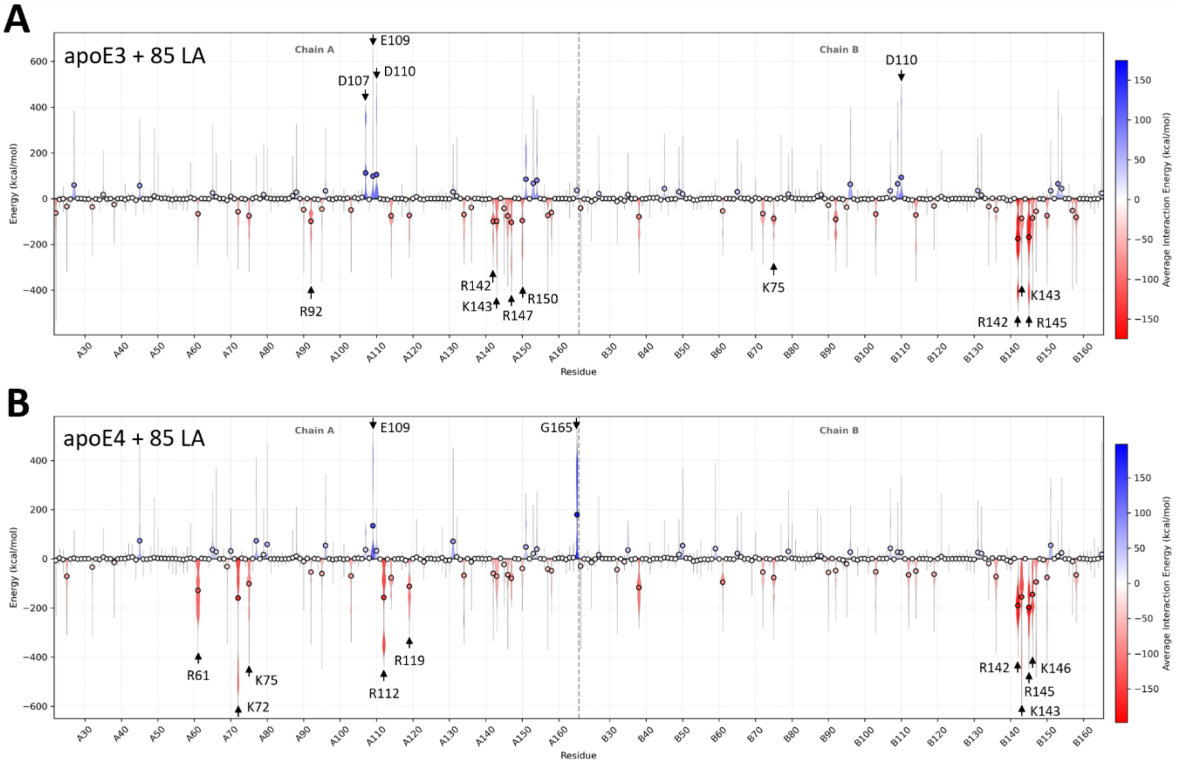


**Supplementary Figure S6. Electrostatic LIE interaction energies between LA and apoE-$NTD_2$ during MD simulations in the presence of 85 LA molecules.** A) Violin plot for apoE3-$NTD_2$; B) violin plot for apoE4-$NTD_2$. The energy scale is symmetric based on the maximum absolute interaction and is colored based on the average energy (marked by the circles), with red for negative (favorable) energies and blue for positive (unfavorable) energies. The ten residues with the strongest interactions are labeled.

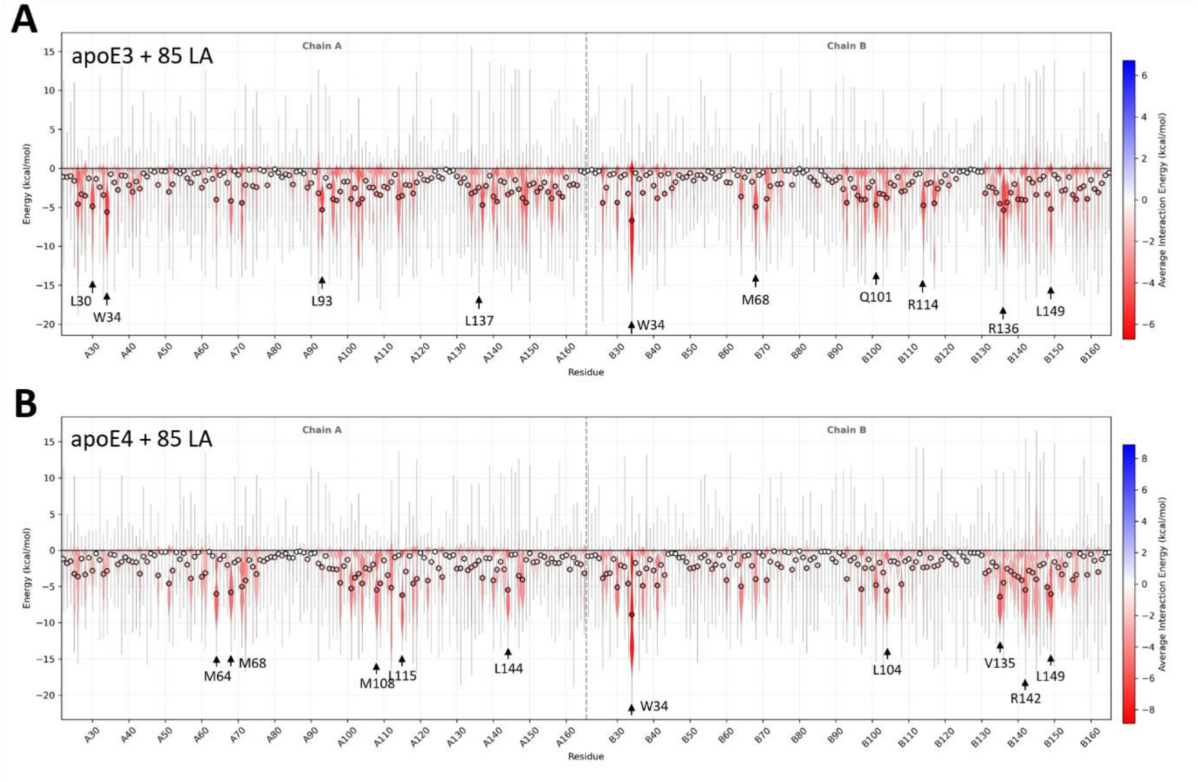


**Supplementary Figure S7. Van der Waals LIE interaction energies between LA and apoE-$NTD_2$ during MD simulations in the presence of 85 LA molecules.** A) Violin plot for apoE3-$NTD_2$, B) violin plot for apoE4-$NTD_2$. The energy scale is symmetric based on the maximum absolute interaction and is colored based on the average energy (marked by the circles), with red for negative (favorable) energies and blue for positive (unfavorable) energies. The ten residues with the strongest interactions are labeled.

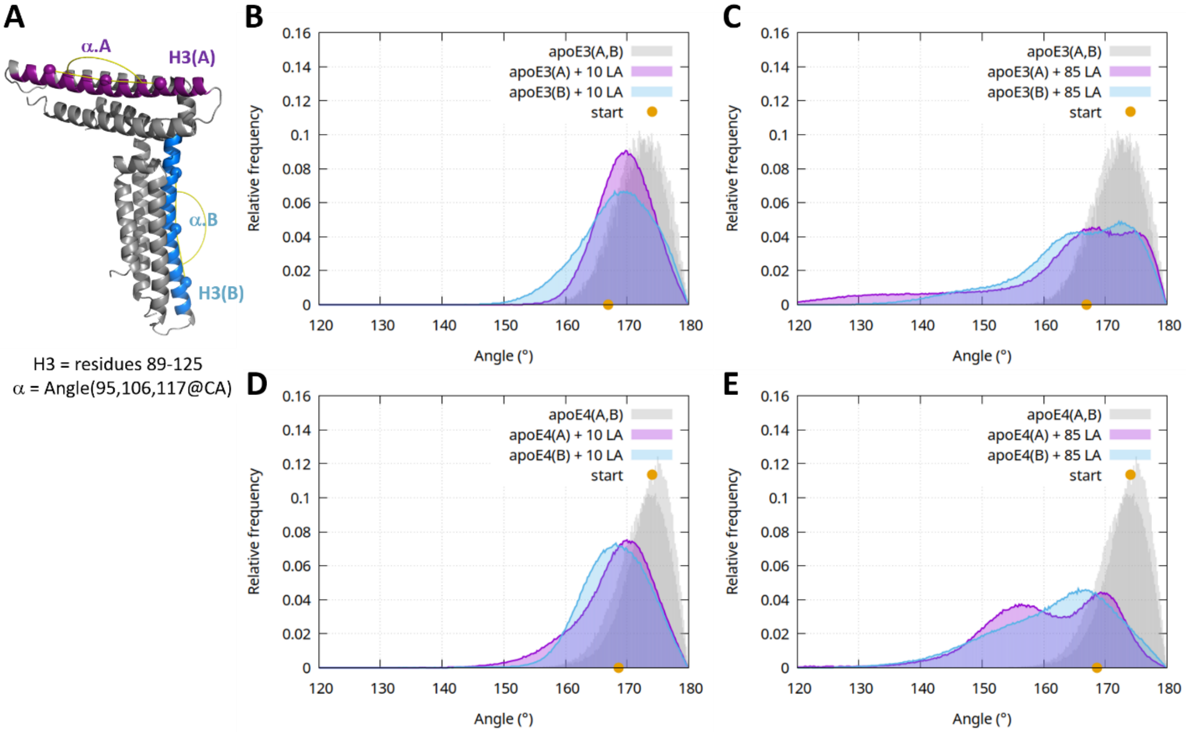


**Supplementary Figure S8. Distribution of the α angle of helix H3 in MD simulations of the apoE-$NTD_2$ in the presence of 10 and 85 LA molecules.** A) Structural representation of H3 and the α angle; B) distribution plots for apoE3-$NTD_2$ with 10 LA; C) apoE3-$NTD_2$ with 85 LA; D) apoE4-$NTD_2$ with 10 LA; E) apoE4-$NTD_2$ with 85 LA. Distributions are represented separately for chain A and B (in purple and blue, respectively). The grey areas represent the α distributions from adaptive MDs of the respective apoE-$NTD_2$ variants in the absence of ligands [2]. The α angles in the initial crystal structures are represented by the orange dot.

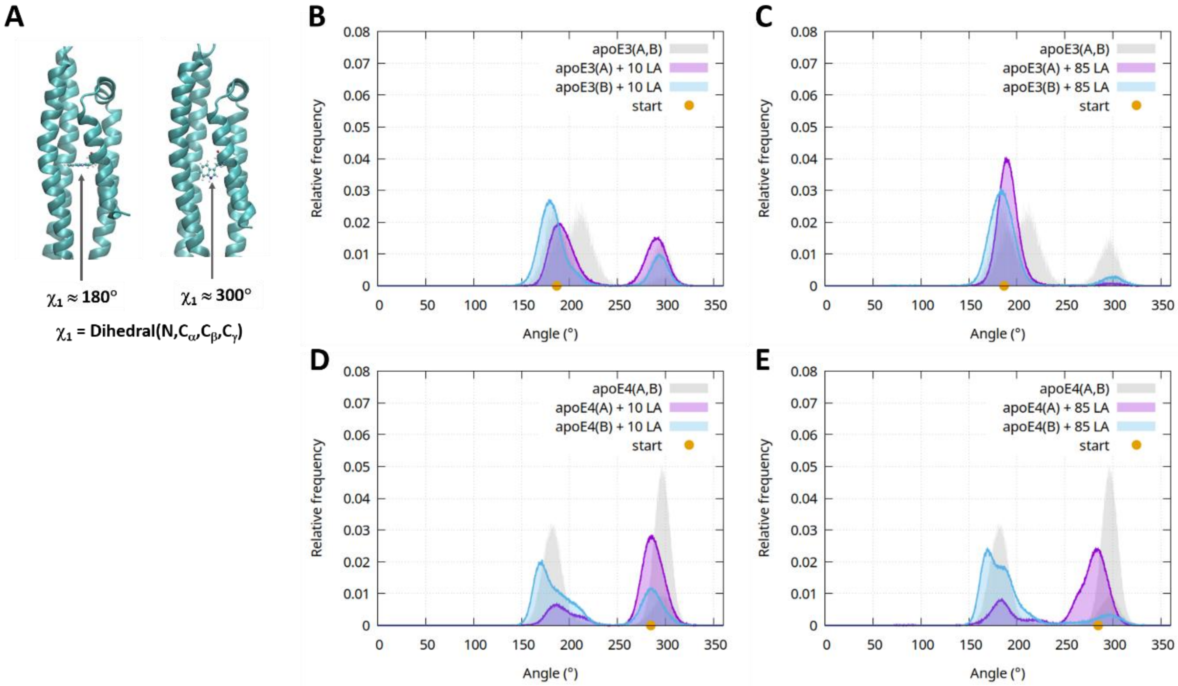


**Supplementary Figure S9. Distribution of the $\chi_1$ dihedral angle (between N–$C_\alpha$–$C_\beta$–$C_\gamma$ atoms) of W34 during MD simulations of apoE-$NTD_2$ in the presence of 10 and 85 LA molecules.** A) Structural representation of W34 and $\chi_1$ dihedral in two main orientations; B) distribution plots for apoE3-$NTD_2$ with 10 LA; C) apoE3-$NTD_2$ with 85 LA; D) apoE4-$NTD_2$ with 10 LA; E) apoE4-$NTD_2$ with 85 LA. Distributions are represented separately for chain A and B (in purple and blue, respectively). The grey areas represent the $\chi_1$ distributions from adaptive MDs of the respective apoE-$NTD_2$ variants in the absence of ligands [2]. The $\chi_1$ angles in the initial crystal structures are represented by the orange dot.

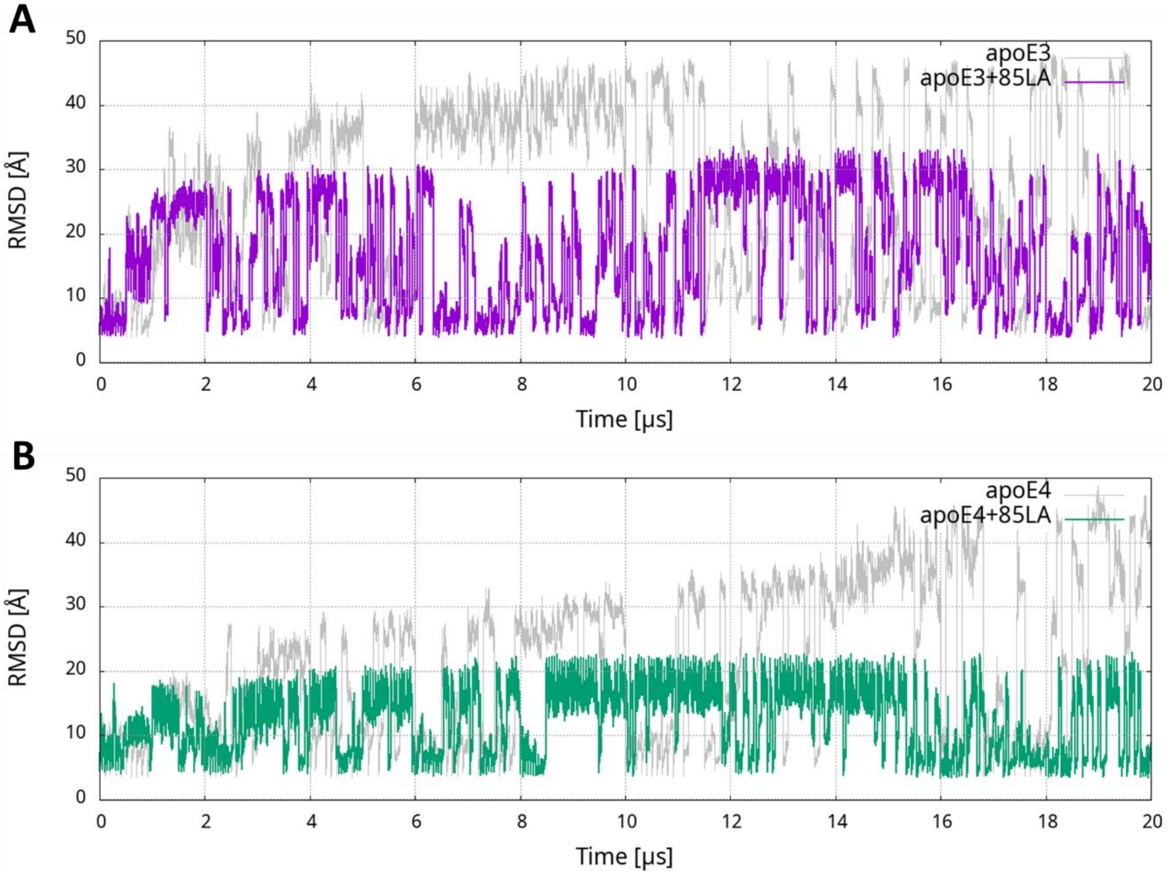


**Supplementary Figure S10. Time evolution of the RMSD of protein $C_α$ atoms in MD simulations of apoE-FL in the presence of 85 LA molecules.** A) ApoE3-FL, B) apoE4-FL. The grey lines represent the RMSD from similar MDs of the respective apoE-FL variant in the absence of ligands [2].

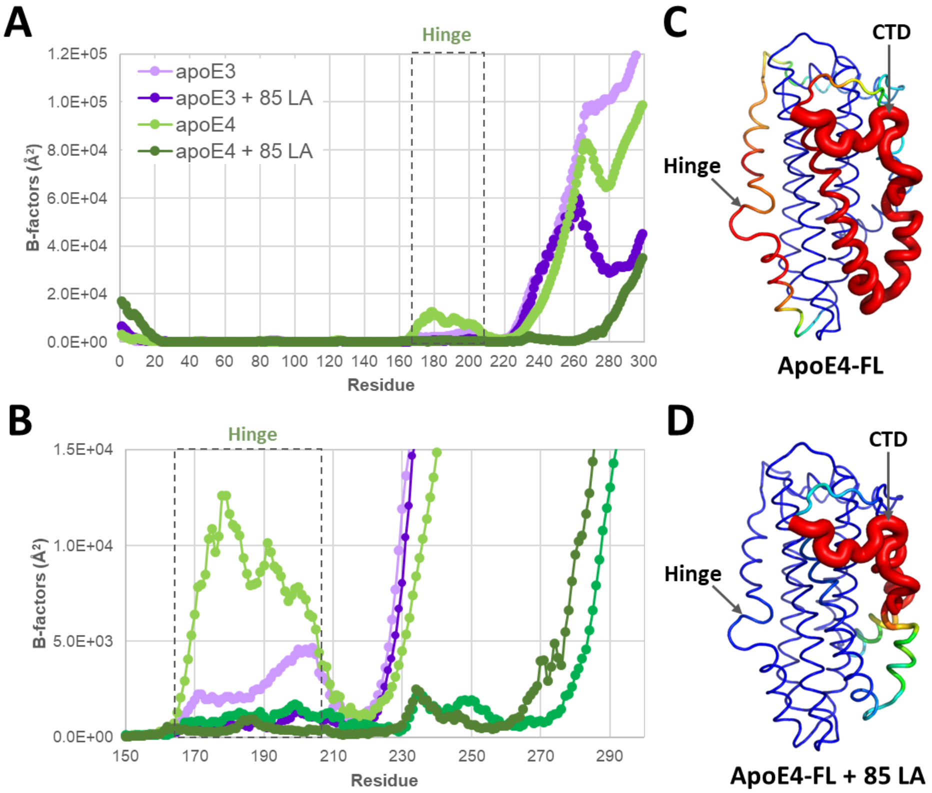


**Supplementary Figure S11. Backbone B-factors of apoE-FL derived from adaptive MDs of apoE-FL in the absence and presence of LA molecules**. A) Full-scale, and B) expanded-scale plots of backbone atom B-factors across the apoE-FL variants in the absence of ligands [2] or in the presence of 85 LA. The hinge region between the NTD and CTD is highlighted by a dashed rectangle in panels A and B. C) Structural mapping of B-factors onto the apoE4-FL initial structure is shown for apoE4-FL alone, and D) apoE4-FL with 85 LA molecules. The putty representation in C and D is colored and scaled by B-factor values ranging from 0 (blue and thin) to 10,000 $Å^2$ (red and thick); the flexible hinge and CTD are labeled for clarity.

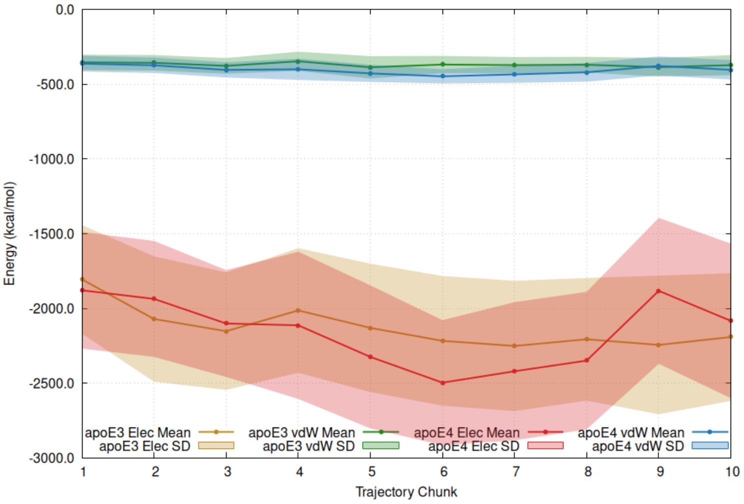


**Supplementary Figure S12. Total LIE interaction energies along the MDs computed for sequential MD chunks of the concatenated trajectories of apoE3-FL and apoE4-FL with 85 LA.** The concatenated adaptive MD was split into ten equal chunks, for which the total LIE electrostatic (Elec) and van der Waals (vdW) components were calculated and the respective mean and S.D. values were extracted. While LA interacted more strongly with apoE4-FL than with apoE3-FL in many chunks, this was not always the case, and the difference was small and not significant when considering the respective S.D.

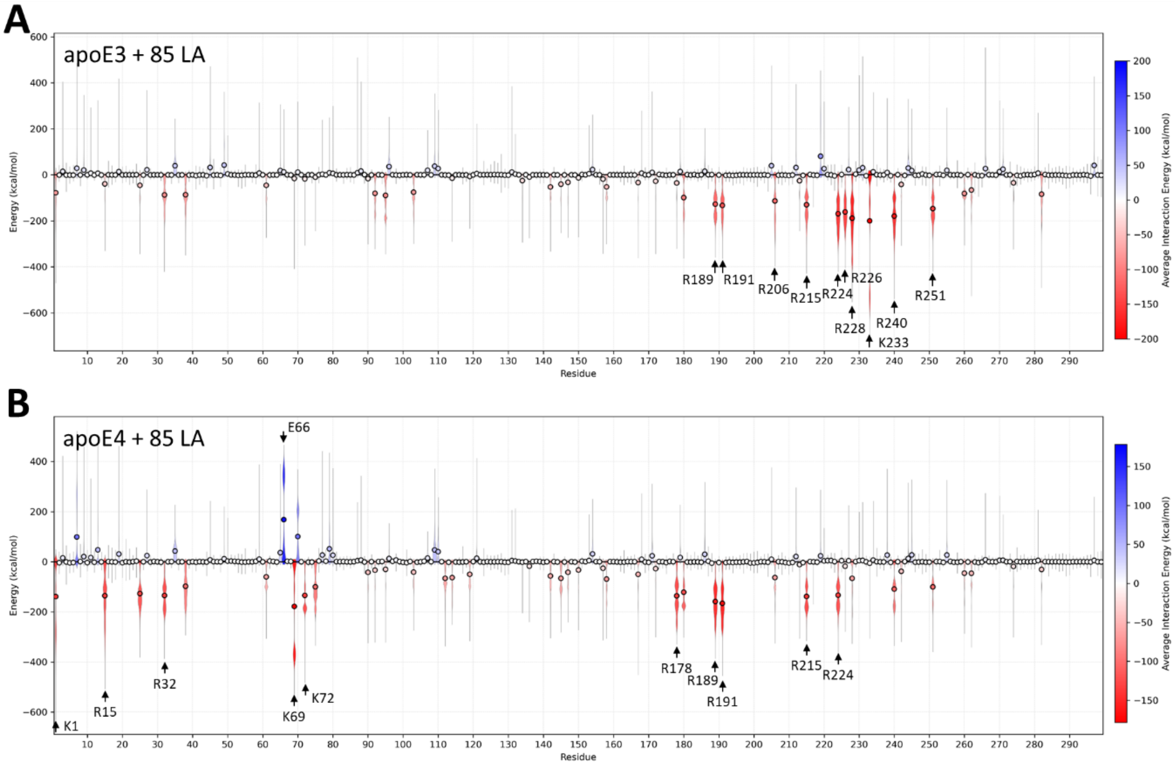


**Supplementary Figure S13. Electrostatic LIE interaction energies between LA and apoE-FL during MD simulations in the presence of 85 LA molecules.** A) Violin plot for apoE3-FL; and B) violin plot for apoE4-FL. The energy scale is symmetric based on the maximum absolute interaction and is colored based on the average energy (marked by the circles), with red for negative (favorable) energies and blue for positive (unfavorable) energies. The ten residues with the strongest interactions are labeled.

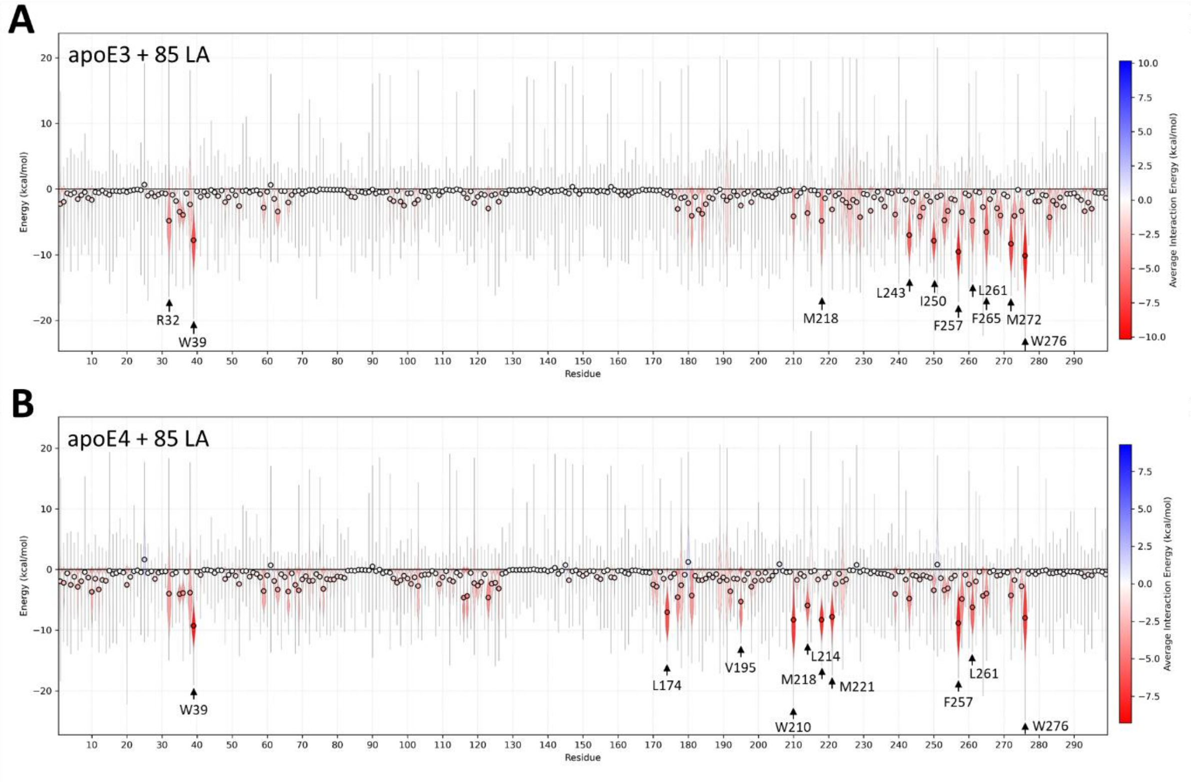


**Supplementary Figure S14. Van der Waals LIE interaction energies between LA and apoE-FL during MD simulations in the presence of 85 LA molecules.** A) Violin plot for apoE3-FL, and B) violin plot for apoE4-FL. The energy scale is symmetric based on the maximum absolute interaction and is colored based on the average energy (marked by the circles), with red for negative (favorable) energies and blue for positive (unfavorable) energies. The ten residues with the strongest interactions are labeled.

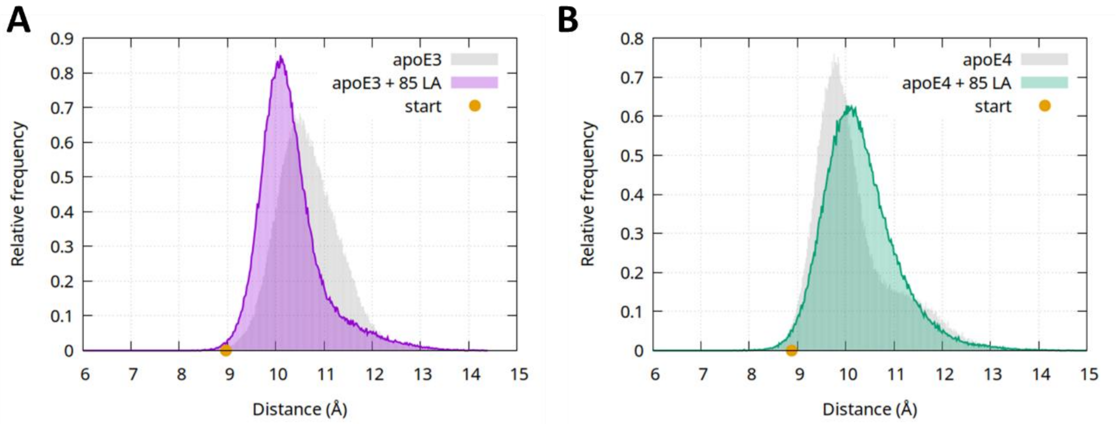


**Supplementary Figure S15. Distribution of the NTD inter-hairpin distance (*d1*) during MD simulations of apoE-FL.** The distances between the helical hairpins H1–H2 and H3–H4 are shown for apoE3-FL (A) and apoE4-FL (B) in the presence of 85 LA molecules. Distance *d1* (Fig. 2D in the main manuscript) is defined as the separation between the center of mass of $C_\alpha$ atoms of residues L30/T67 and that of L104/L149. Lines and shading represent the distributions of *d1* in the presence of LA. Corresponding distributions in the absence of LA (apoE-FL only) [2] are shown as superimposed grey regions. Distance *d1* measured in the NMR structure is indicated by an orange circle on the x-axis.

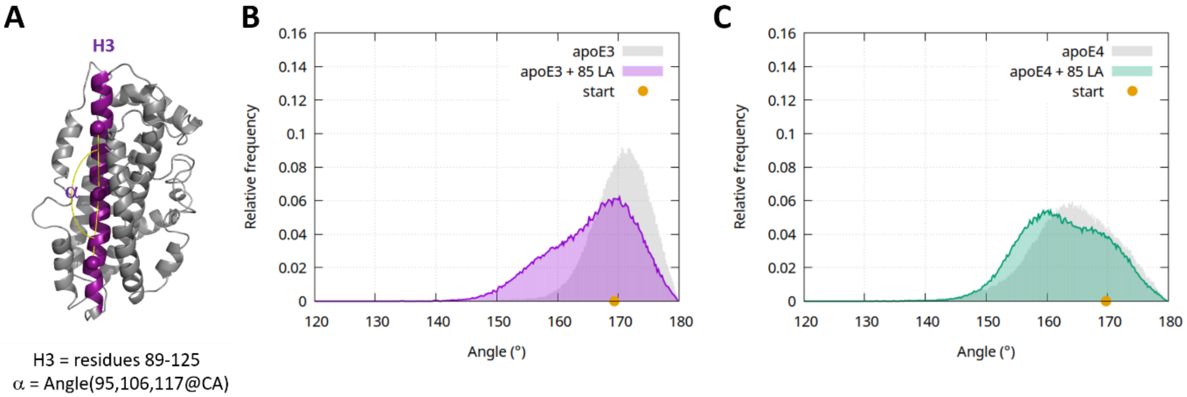


**Supplementary Figure S16. Distribution of the α angle of helix H3 in MD simulations of apoE-FL in the presence of 85 LA molecules.** A) Structural representation of H3 and the α angle, B) distribution plots for apoE3-FL with 85 LA, and C) apoE4-FL with 85 LA. The grey areas represent the α distributions from adaptive MDs of the respective apoE-FL variant in the absence of ligands [2]. The α angles in the initial NMR structures are represented by the orange dot.

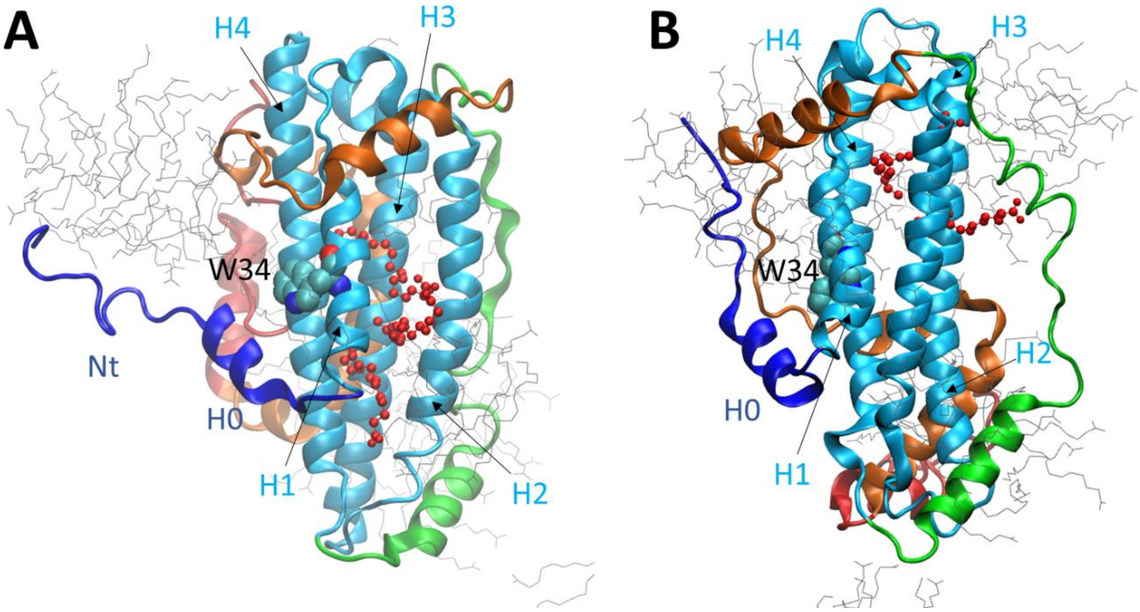


**Supplementary Figure S17**. **Illustration of LA penetration into the NTD helix bundle of apoE-FL.** A) MD snapshots of apoE3-FL with 85 LA, and B) apoE4-FL with LA. W34 is represented by spheres, the bulk LA as grey lines, LA inside the helix bundle as red ball-and-sticks, and the protein as cartoons of the same colors as in Figs. 1A-1B in the main manuscript.

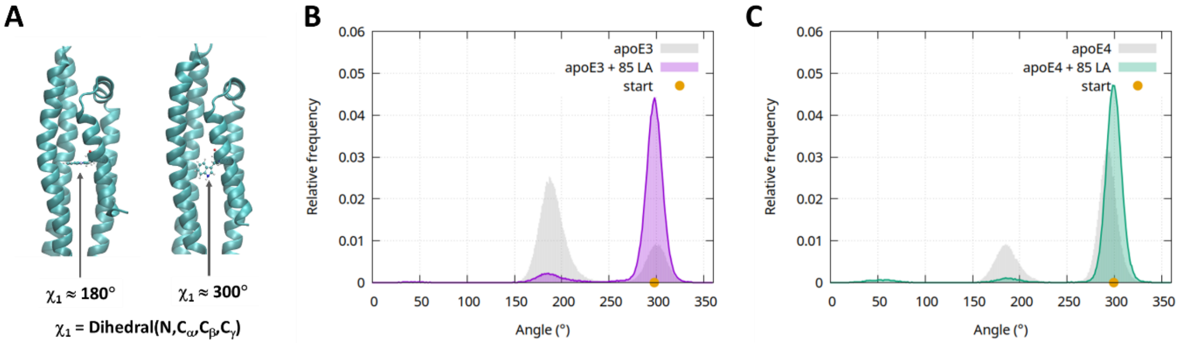


**Supplementary Figure S18. Distribution of the $\chi_1$ dihedral angle (between N–$C_\alpha$–$C_\beta$–$C_\gamma$ atoms) of W34 during MD simulations of apoE-FL in the presence of 85 LA molecules.** A) Structural representation of W34 and $\chi_1$ dihedral in two main orientations; B) distribution plots for apoE3-FL with 85 LA; C) apoE4-FL with 85 LA. The grey areas represent the $\chi_1$ distributions from adaptive MDs of the respective apoE-FL variants in the absence of ligands [2]. The $\chi_1$ angles in the initial NMR structures are represented by the orange dot.

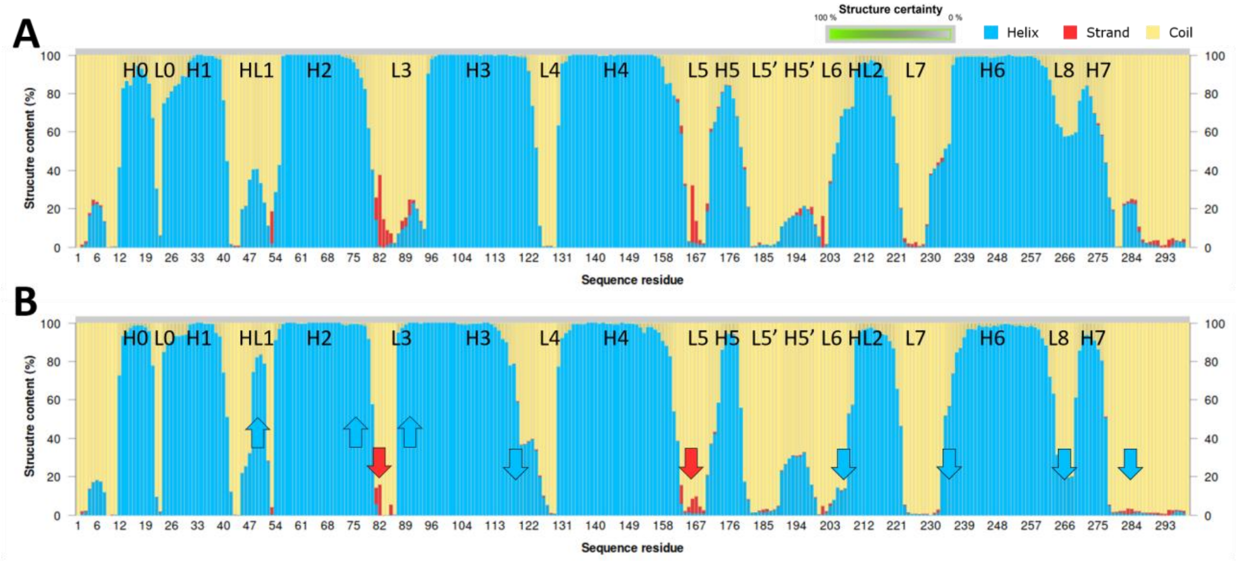


**Supplementary Figure S19**. **Secondary structure by residue in the MD simulations of free apoE-FL.** A) ApoE3-FL, and B) apoE4-FL [2]. The main differences are highlighted by the arrows represented in B, showing the increase or decrease in structures (blue for helix and red for strand) in B compared to A [3,4]. The secondary element assignments are labeled above the plots.

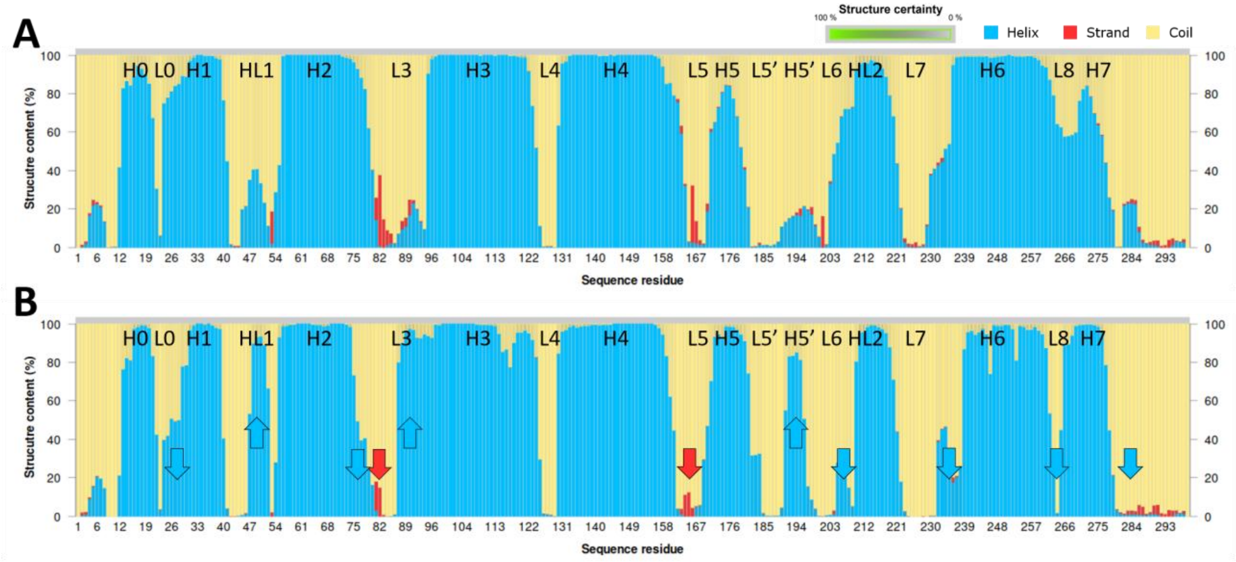


**Supplementary Figure S20. Secondary structure by residue in the MD simulations of apoE3-FL.** A) ApoE3-FL free, and b) apoE3-FL with LA. The main differences are highlighted by the arrows in B, indicating increases or decreases in structure (blue for helix and red for strand) compared to A. The secondary element assignments are labeled above the plots.

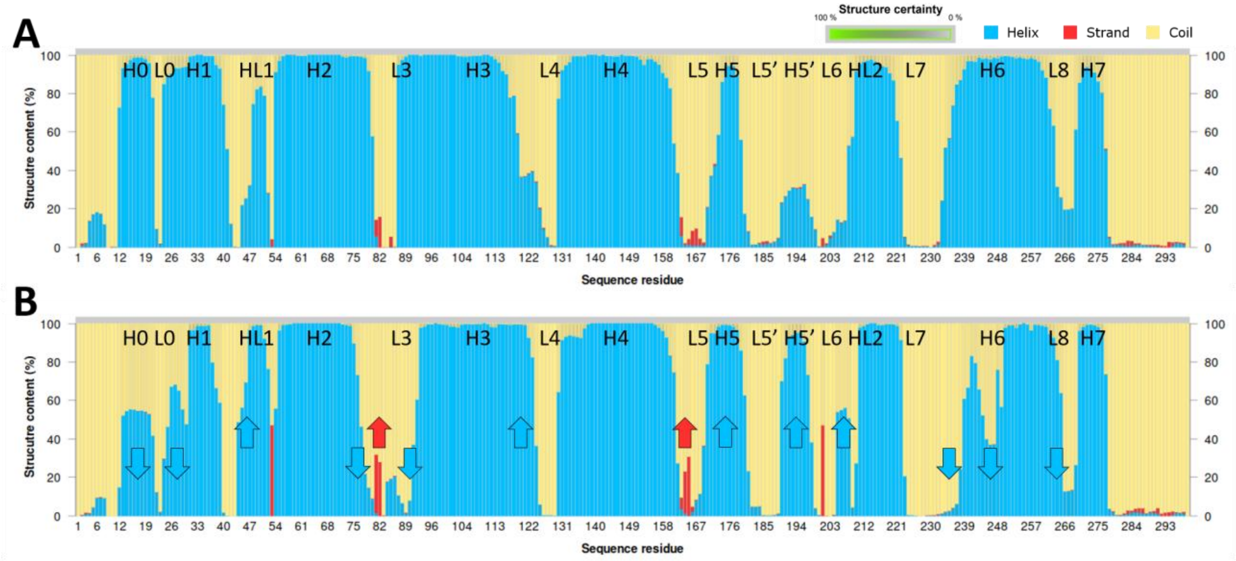



**Supplementary Figure S21. Secondary structure by residue in the MD simulations of apoE4-FL.** A) ApoE4-FL free, and B) apoE4-FL with LA. The main differences are highlighted by the arrows in B, indicating increases or decreases in structure (blue for helix and red for strand) compared to A. The secondary element assignments are labeled above the plots.

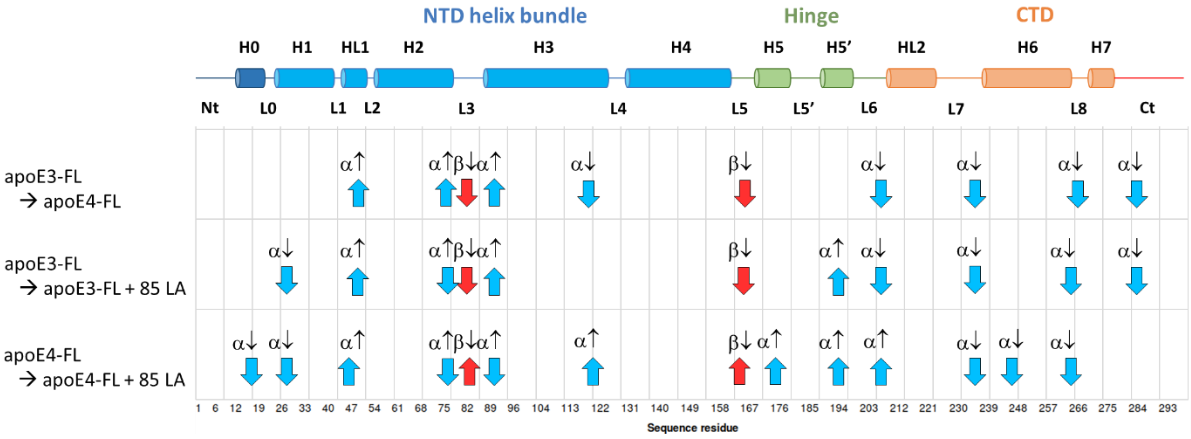



**Supplementary Figure S22. Summary of changes in secondary structure by residue in the MD simulations of apoE-FL, comparing free apoE3-FL with apoE4-FL, and the apoE-FL variants with and without LA**. The main differences are illustrated by the arrows shown in Figs. S19-S21, showing the increase (up arrows) or decrease (down arrows) in secondary structure (blue for helix and red for strand) and the corresponding abbreviated names (α for helix and β for strand). The secondary element assignments are labeled and schematically represented at the top.

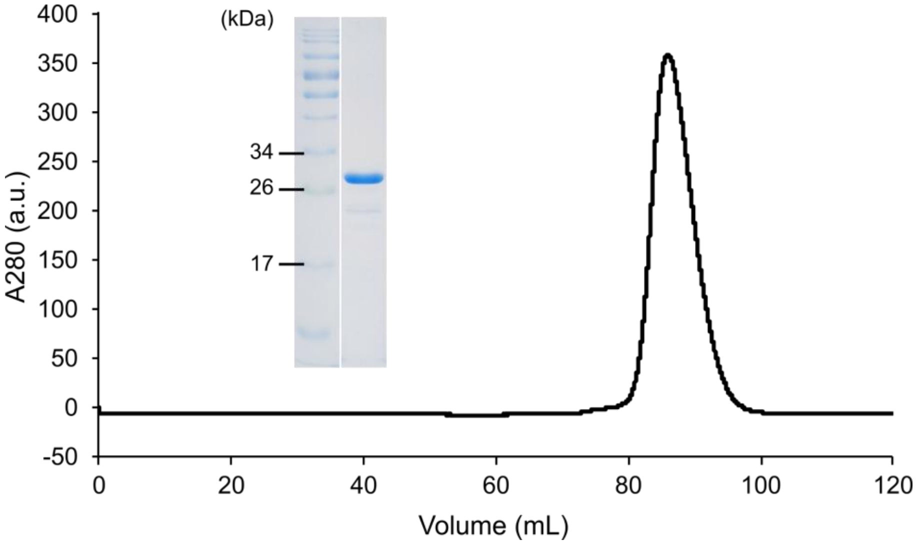


**Supplementary Figure S23. Size-exclusion chromatography profile of apoE4-NTD (isotopically unlabelled apoE4(1–203**), HiLoad Superdex 200 pg 16/600 (GE Healthcare)). Inlet: SDS-PAGE of isotopically labeled NMR sample (tris-glycine 10% acrylamide). ApoE4-NTD migrates with a higher apparent molecular weight (26–34 kDa) than its theoretical molecular weight (23,517 Da). From the Size-Exclusion Chromatography profile and SDS-PAGE, we assume that the protein was obtained in a monomeric state.

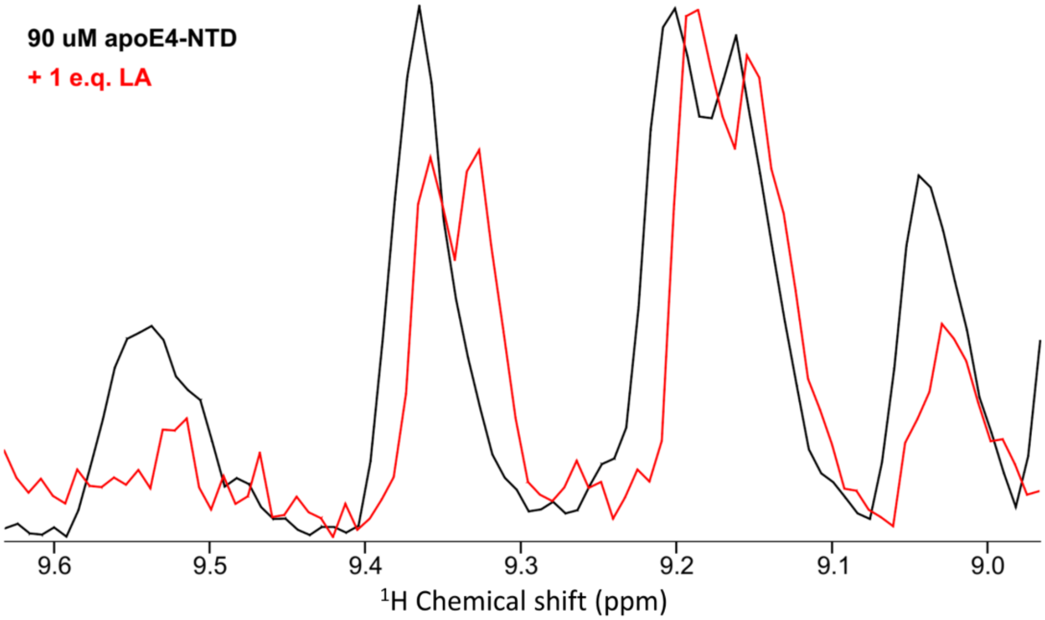


**Supplementary Figure S24. Positive projection of $^1H$-$^{15}N$ HSQC (figure 4A) $^1H$ chemical shift axis without (black) and with LA (red).** Notice the decrease in signal-to-noise ratio of W34 backbone peak (9.5–9.6 ppm).

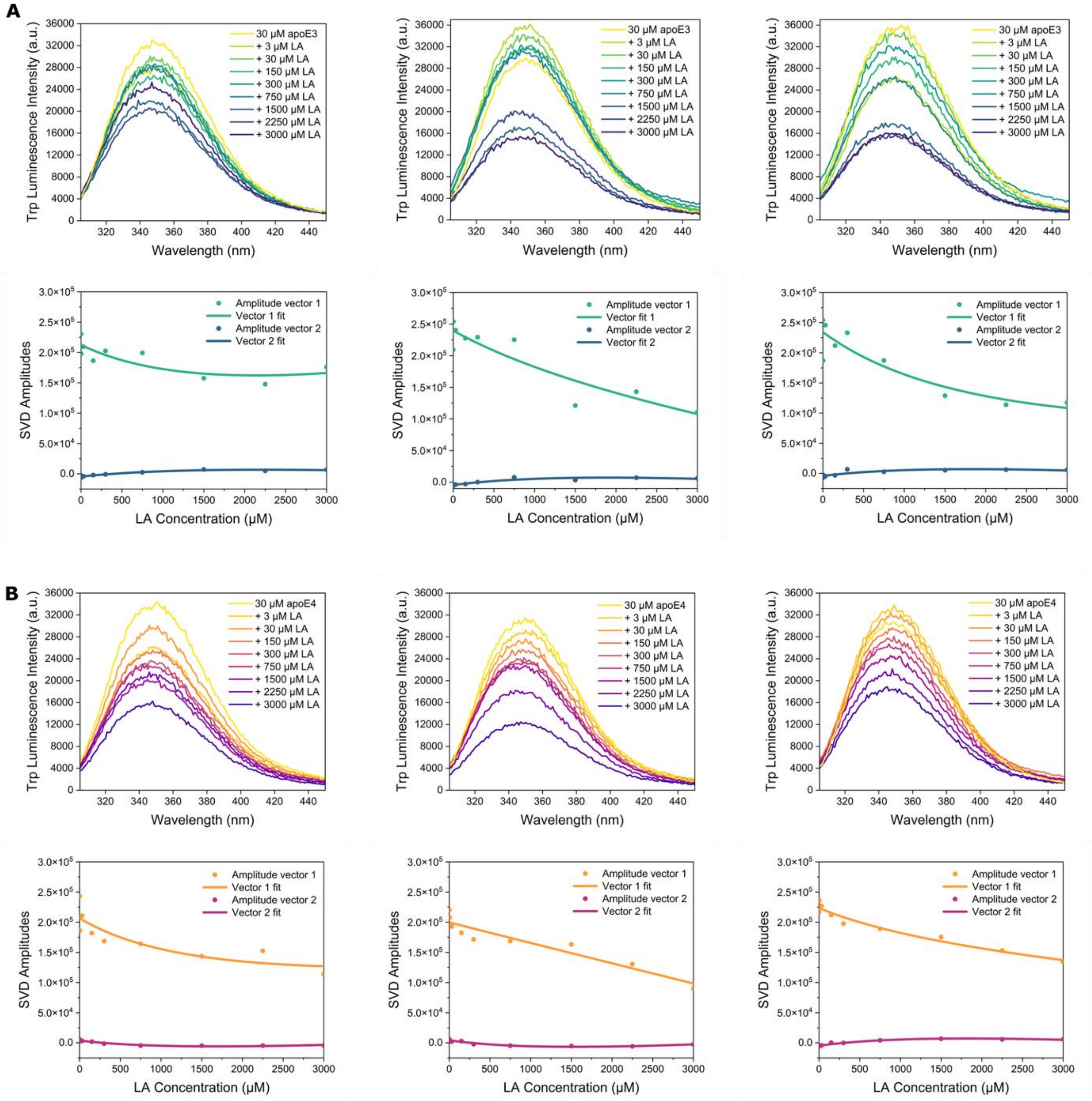


**Supplementary Figure S25. Individual biological replicates of Trp emission measurements.** Trp emission spectra averaged from three technical replicates of apoE3-FL (A) or apoE4-FL (B) mixed with various LA concentrations (up) and corresponding multivariate SVD analysis of the datasets performed in KinTek Explorer (down). The SVD-derived amplitudes (individual data points) were globally fitted (solid line) to a single-step binding model (apoE-FL + LA ⇌ apoE-FL–LA). The LA control spectrum is presented in Supplementary Fig. S26.

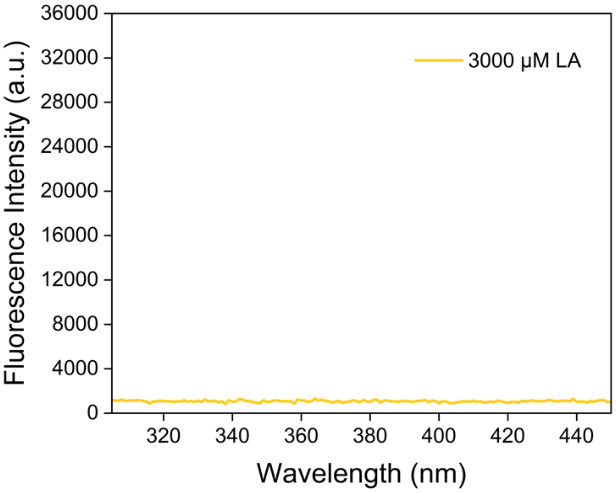


**Supplementary Figure S26. Fluorescence emission of a 3,000 µM LA control sample**, confirming that LA alone does not emit fluorescence after excitation at 280 nm.

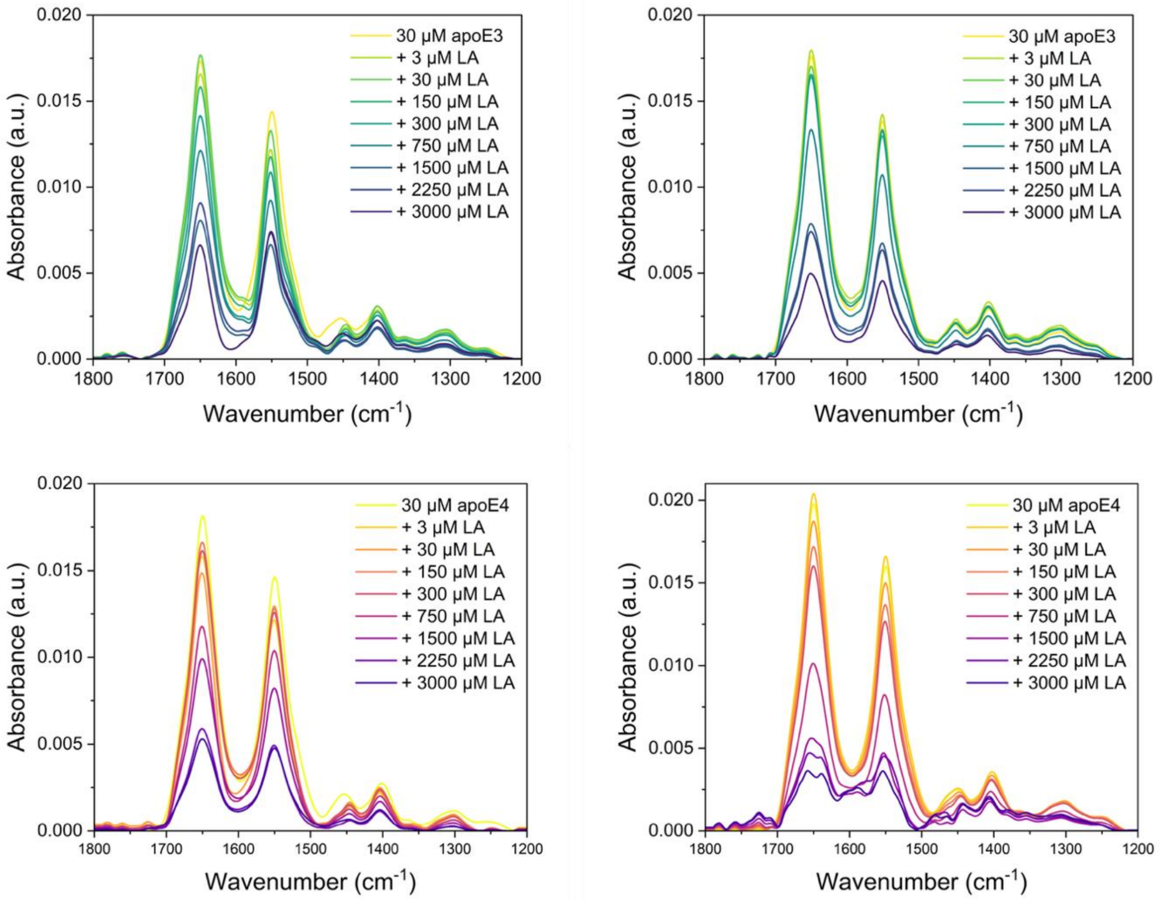


**Supplementary Figure S27. ATR-FTIR absorbance spectra of apoE3-FL (up) and apoE4-FL (down) with various LA concentrations.** Each biological replicate is averaged from two technical replicates. The spectra were cut to the region 1,800–1,200 $cm^{-1}$, capturing the Amide I and Amide II peaks. There is no shift in the peak maxima, indicating no change in the secondary structure between the samples.

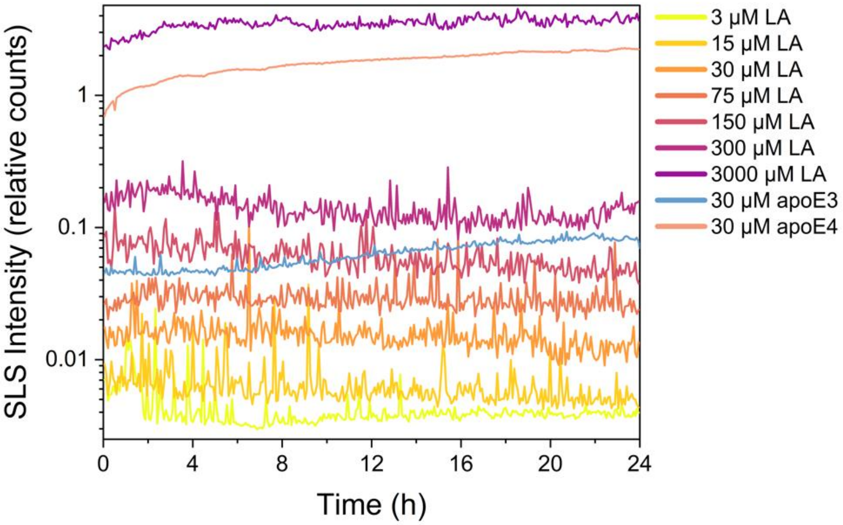


**Supplementary Figure S28. SLS measurement of control samples containing apoE3-FL, apoE4-FL or LA at various concentrations.** Each curve is averaged from three biological replicates. Negative control samples containing 3–3,000 µM LA without apoE-FL showed concentration-dependent scattering intensity that remained stable over 24 hours, with no significant increase. In the sample containing 3,000 µM LA, the light scattering was significantly higher compared to all other samples, including the aggregation-prone apoE4-FL control. This intrinsic scattering of LA can be explained by LA self-assembling into micelle-like particles. In contrast, when LA at various concentrations was mixed with either apoE3-FL or apoE4-FL, light scattering was decreased compared to apoE alone (Fig. 6A and Supplementary Fig. S29). This suggests that LA formations are sequestered by apoE-FL binding, which prevents their self-assembly.

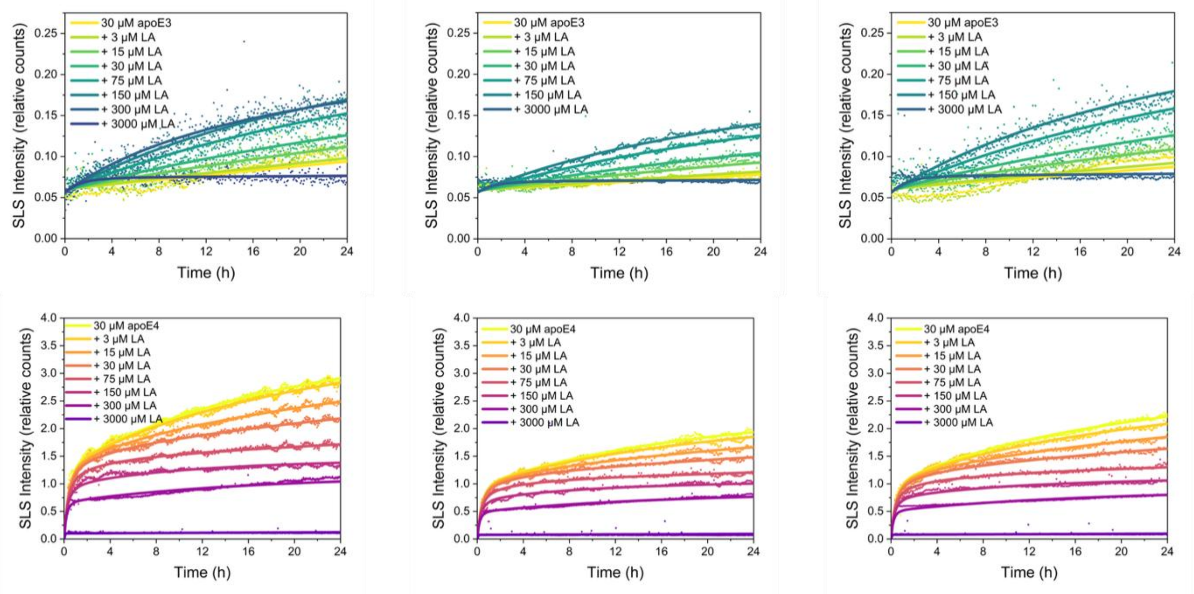


**Supplementary Figure S29. Individual biological replicates of SLS measurements of apoE3-FL (up) and apoE4-FL (down) with various LA concentrations**. Each biological replicate is averaged from three technical replicates. Measured SLS intensities (individual data points) were globally fitted (solid lines) in KinTek Explorer using the model detailed in Supplementary Fig. S30.

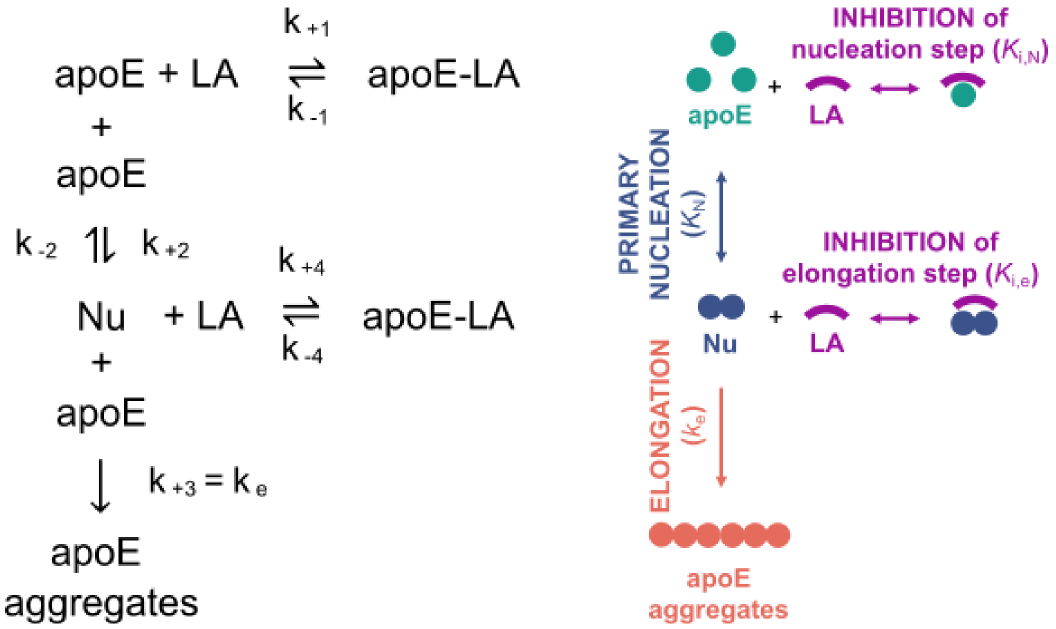


**Supplementary Figure S30. Model of apoE-FL aggregation and its inhibition by LA, determined from kinetic analysis of the SLS data.** The figure depicts individual rate constants (left) and corresponding apparent equilibrium association and dissociation constants (right). The elongation step is irreversible based on the analysis. Nu = nucleus.

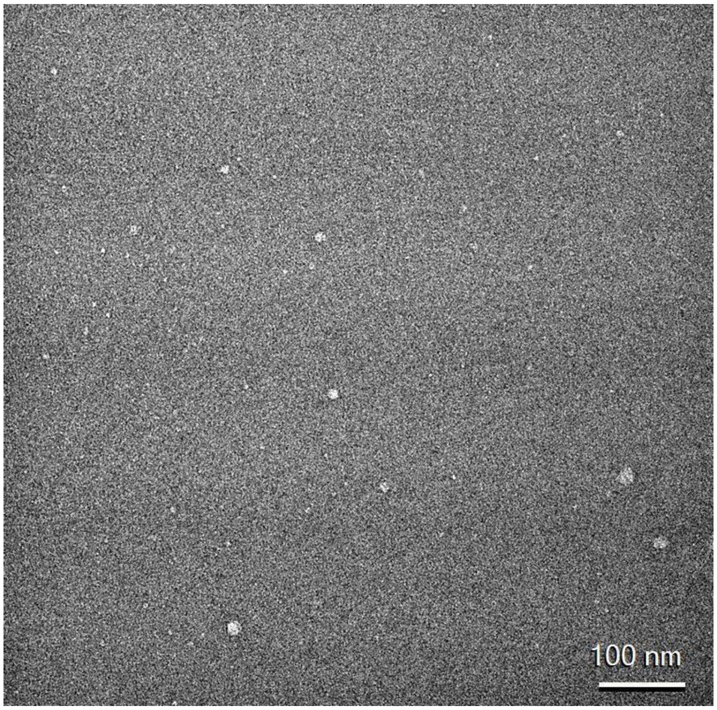


**Supplementary Figure S31. TEM image of a 3,000 µM LA control sample after 24 h of incubation at 37 °C.** White species in the image are micelle-like particles formed from LA.
